# Genetic Timers let-7 and LIN-41/TRIM71 Control Neuronal Maturation Across the Juvenile to Adult Transition

**DOI:** 10.64898/2026.12.01.770646

**Authors:** Craig Robert Peters, Hee Kyung Lee, Dalton Chase Patterson, Sharrell Greene, HaoSheng Sun

**Author notes:** Correspondence (H.S.). These authors contributed equally (Craig Robert Peters, Hee Kyung Lee).

## Abstract

The cell-intrinsic determinants of neural circuit and behavioral maturation into adulthood remain poorly understood. *Caenorhabditis elegans*, whose invariant postembryonic cell lineage and fully mapped nervous system allow developmental events to be tracked with single-neuron precision, offers a tractable system to address this question. Here, we show that the conserved microRNA *let-7* and its target, the RNA-binding protein LIN-41/TRIM71, act as a cell-intrinsic timer of circuit and behavioral maturation. Using quantitative, high-resolution locomotor tracking, we define a stereotyped developmental trajectory from juvenile to adult stages, marked by increasing speed and forward-locomotor bias. Loss of *let-7* function prevents the normal downregulation of LIN-41 and causes animals to retain juvenile-like locomotor behavior into adulthood, while loss of *lin-41* function causes premature, but ultimately unsustained, acquisition of mature locomotor features. We show that LIN-41 and *let-7* are broadly regulated across the postmitotic nervous system, and identify the AIB interneuron, a first-layer node in the circuit governing the forward-backward decision, as a specific site of action of behavioral maturation. AIB’s own behavioral contribution changes across development, and preventing the developmental decline of LIN-41 within AIB alone is sufficient to block behavioral maturation. Cell-type-specific transcriptomic profiling of AIB identifies the cadherin CDH-5 as a LIN-41/*let-7*-regulated effector whose loss is sufficient to drive precocious, though partial, behavioral maturation. We further show that CDH-5 and LIN-41 shape the developmental remodeling of AIB’s synaptic output in the vicinity of the command interneuron AVA, which coincides with a parallel developmental decline in AVA activity. Together, these findings outline a molecular pathway - from a conserved genetic timer, through a cell-adhesion molecule, to synaptic connectivity and circuit activity - that contributes to the maturation of behavior, independent of the hormonal signals that mediate analogous transitions in vertebrates.

## INTRODUCTION

The transition from juvenile to adulthood represents a critical developmental window during which neuronal circuits undergo extensive structural and functional refinement to support mature behavioral outputs. In mammals, this transition is associated with circuit refinement, changes in neuronal excitability, shifts in neuromodulatory tone, and the emergence of adult behavior.^1–5^ Because these changes coincide with dramatic shifts in endocrine state, including activation of the hypothalamic-pituitary-gonadal (HPG) axis and fluctuations in sex steroids, most studies have attributed adolescent neuronal maturation to cell-extrinsic signals.^6^ Decades of work have established that gonadal hormones and other extrinsic cues exert profound regulatory effects on the timing and extent of postnatal postmitotic neuronal maturation, shaping the trajectories from adolescence to adulthood in rodents and humans.^6,7^ Although these external influences play powerful roles, the degree to which neurons rely on intrinsic developmental programs to orchestrate the timing and trajectory of maturation remains poorly understood. This gap in understanding is particularly striking given the consistent, highly ordered sequence in which neuronal maturation unfolds. In *Caenorhabditis elegans*, postembryonic development follows an essentially invariant cell lineage,^8^ and in humans, puberty proceeds through a fixed sequence of physical stages (Tanner stages) even as their absolute timing varies across individuals,^9,10^ with a substantial fraction of that remaining timing variation itself under genetic control.^11^ This suggests that intrinsic developmental programs, rather than extrinsic cues alone, play a central role in coordinating the orderly transition from juvenile to adult neuronal identity.

Across species, temporal patterning mechanisms ensure that developmental events occur in a coordinated sequence. Heterochronic genes, first characterized in *C. elegans*,^12,13^ provide a canonical framework for such timing control, with the conserved microRNA *let-7* and its target RNA-binding protein (RBP) LIN-41/TRIM71 acting as key regulators of the juvenile-to-adult transition.^14,15^ This axis is deeply conserved: in vertebrates, *let-7* family microRNAs regulate the timing of neural stem cell commitment and differentiation by controlling exit from self-renewal,^16^ and the human ortholog TRIM71 has its own essential, conserved roles in neural progenitor development.^17,18^ Yet whether this module functions as a cell-intrinsic timer of postmitotic neuronal maturation, after neurons have already differentiated, has remained unresolved.

In *C. elegans*, heterochronic genes are already known to time neuronal maturation in several contexts: *lin-14* times synaptic remodeling of the DD motor neurons,^19^ and the *lin-4*→LIN-14 axis acts as a pan-neuronal timer of transcriptional and behavioral maturation earlier in development.^20^ The *let-7*→LIN-41 axis itself has separately been shown to time two more specialized processes: sexually dimorphic neuronal differentiation restricted to the male nervous system,^21^ and the age-dependent decline in injury-induced axon regeneration.^22^ Further upstream, the Makorin *lep-2* and the long non-coding RNA *lep-5* independently schedule sexual maturation of the nervous system by destabilizing LIN-28, the conserved upstream regulator of *let-7* biogenesis, acting cell-autonomously rather than through a single central timer.^23–25^ Whether the *let-7*→LIN-41 axis itself also functions as a general timer of ordinary circuit and behavioral maturation, shared across sexes and independent of injury, has not been tested. Notably, one of the strongest genetic loci associated with the timing of human puberty itself is *LIN28B*,^26,27^ the vertebrate ortholog of *lin-28*, which acts upstream of the *let-7*→LIN-41 axis studied here.

Here, we show that the *let-7*→LIN-41 axis functions as exactly this kind of general, cell-intrinsic timer. LIN-41 and *let-7* are broadly regulated across the postmitotic nervous system, and genetic manipulation of both genes demonstrates that this axis is causally required for normal behavioral maturation. We identify the AIB interneuron, a first-layer node in the circuit governing the forward-backward locomotor decision, as a specific site of this timer’s action: AIB’s own contribution to behavior changes across development, and preventing the normal developmental decline of LIN-41 within AIB alone is sufficient to block behavioral maturation. Using cell-type-specific transcriptomic profiling of AIB, we identify the cadherin *cdh-5* as a LIN-41/*let-7*-regulated effector that drives developmental remodeling of AIB’s synaptic output and contributes to the maturation of downstream circuit activity. Together, these findings trace a continuous molecular pathway that governs the maturation of behavior independent of hormonal signaling: from a conserved genetic timer, through a cell-adhesion molecule, to synaptic connectivity and circuit activity. Our findings position the *let-7*→LIN-41 module as an intrinsic developmental clock that gates the onset of adult neuronal properties, complementing the earlier-acting *lin-4*→LIN-14 timers^20^ and providing a mechanistic foundation for understanding conserved timing mechanisms in more complex nervous systems.

## RESULTS

### Behavioral maturation during the larval-to-adult transition

To establish a quantitative framework for neuronal circuit maturation, we characterized locomotor behavior across the L3, L4, and adult stages of *C. elegans* using automated multi-worm tracking (Fig. 1A, B). Across a panel of morphological, postural, and locomotor parameters, animals showed a clear, stage-dependent behavioral trajectory (Fig. 1C). Body length and wavelength increased progressively from L3 to L4 to adulthood (Fig. 1D, E), consistent with continued growth through the final larval stages. Juvenile (L3/L4) animals moved more slowly than adults, and this increase in adult speed persisted even after correcting for body size, indicating that the change reflects altered locomotor output rather than simply a longer length (Fig. 1F). Across development, animals shifted toward forward-biased locomotion: percent time and distance spent moving forward increased, and net forward-minus-backward distance rose sharply by adulthood (Fig. 1H), while percent time and distance spent moving backward, along with reversal frequency, deceased correspondingly (Fig. 1I). Notably, several of these measures (percent forward/backward time and distance) did not differ significantly between L3 and L4, with the largest changes emerging between L4 and adulthood, suggesting that the behavioral transition is concentrated late in the larval-to-adult switch rather than occurring gradually across L3 to L4. Juvenile animals also displayed more frequent omega bends and greater idle time than adults (Fig. 1G). Together, these data define a reproducible behavioral maturation trajectory, marked by increased speed and a shift from reversal-prone to forward-persistent locomotion (Fig. 1J), that provides a quantitative behavioral scaffold for dissecting the underlying circuit and molecular mechanisms. These changes were consistent across independent cohorts, and the same trajectory was reproduced in an earlier, separate study,^20^ indicating that this trajectory reflects an intrinsic developmental program rather than one dependent on particular environmental or laboratory conditions.

**Figure 1.**
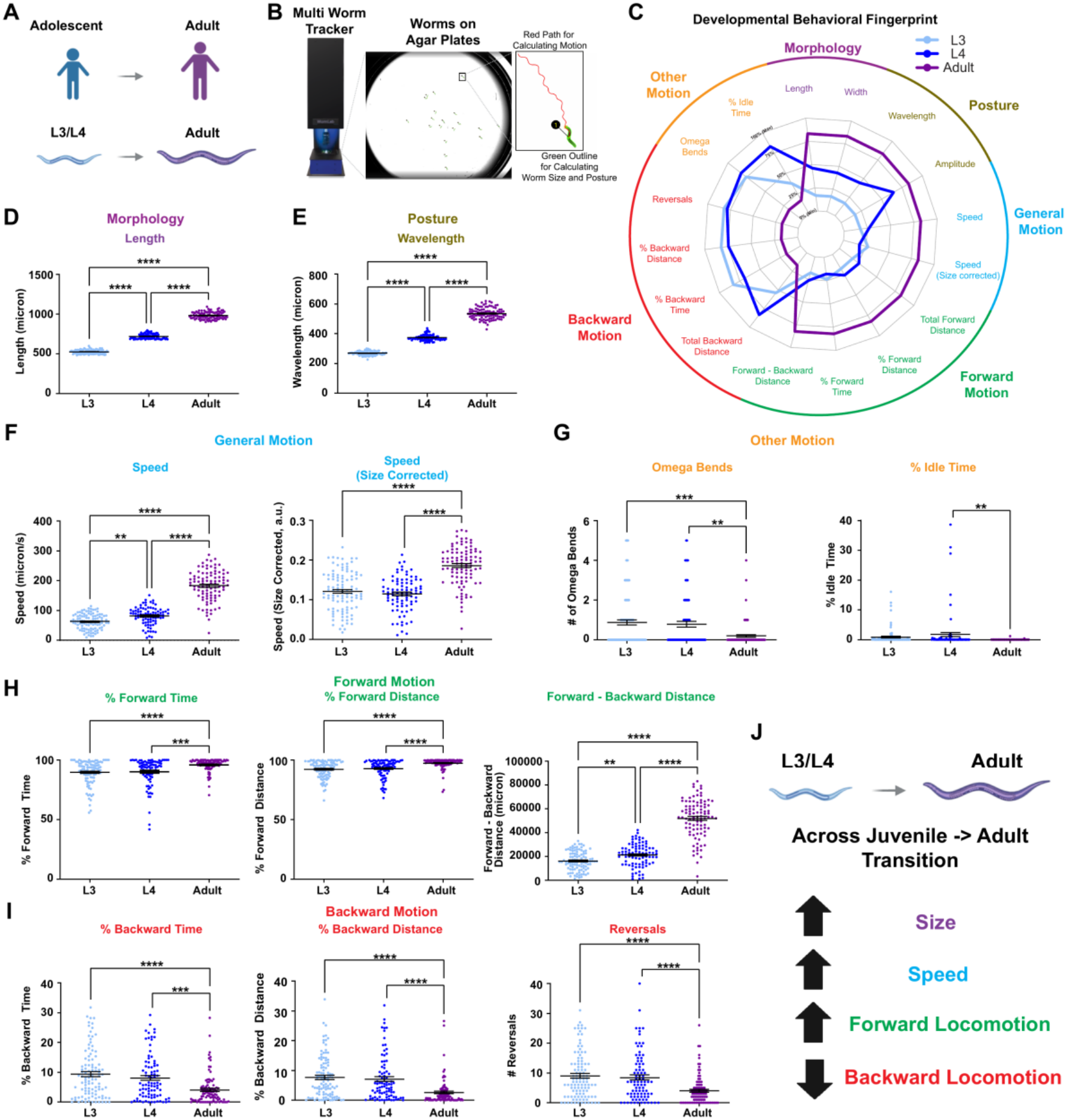
Developmental changes in *C. elegans* locomotor behavior across the L3, L4, and adult stages. **(A)** Schematic illustrating the developmental transitions examined: human adolescent-to-adult maturation (top, for conceptual framing) and the analogous *C. elegans* L3/L4-to-adult transition (bottom) analyzed in this study. **(B)** Behavioral quantification workflow using a Multi-Worm Tracker: animals are imaged on an agar plate (center), and individual worm trajectories (red) and body postures (green) are extracted for each tracked animal (right, inset). **(C)** Radar plot (“developmental behavioral fingerprint”) summarizing normalized (0-100%, min-max scaled) values for morphology, posture, and locomotor parameters across L3 (light blue), L4 (navy), and adult (purple) animals. Axis categories are color-coded by domain: Morphology (purple), Posture (gold), General Motion (blue), Forward Motion (green), Backward Motion (red), and Other Motion (orange). **(D)** Body length. **(E)** Body wavelength. **(F)** Crawling speed (left) and body-length-corrected speed (right). **(G)** Number of omega bends (left) and percent time idle (right). **(H)** Percent time spent in forward locomotion (left), percent distance traveled forward (center), and net forward-minus-backward distance traveled (right). **(I)** Percent time spent in backward locomotion (left), percent distance traveled backward (center), and number of reversal events (right). **(J)** Summary schematic of the principal behavioral changes from L3/L4 to adulthood: increased body size and speed, increased forward locomotion, and decreased backward locomotion. For D-I: each dot represents one animal; L3, n = 106; L4, n = 88; Adult, n = 97, pooled from 2 independent experiments/cohorts. Black bars indicate mean ± SEM. Statistical comparisons by one-way ANOVA with Tukey’s multiple comparisons test; **p < 0.01, ***p < 0.001, ****p < 0.0001.

### Developmental decline of LIN-41/TRIM71

We next wanted to identify molecular regulators that coincided with these developmentally-regulated locomotor behavioral changes. Previous work has identified *let-7*-mediated downregulation of LIN-41 between L3 and adulthood in mitotic epithelial, muscle, and germline tissues (Fig. 2A).^15^ We sought to determine whether this temporally aligned pattern of LIN-41 expression and *let-7*-dependent regulation was also present in the *C. elegans* postmitotic nervous system. Using a CRISPR knock-in GFP fluorescent reporter labeling endogenous LIN-41 protein overlapped with a pan-neuronal RFP marker (Supplementary Fig. 1), we found that neuronal LIN-41 expression significantly decreases during the L3/L4-to-adult transition (Fig. 2B), consistent with observations in other tissue types.^15^ GFP was undetectable in most neurons by late L4/adulthood, except in OLL and AVB, which consistently showed strong residual expression into adulthood, and in AIB, which showed weaker expression that was not consistently observed across animals (Supplementary Fig. 2).

**Figure 2.**
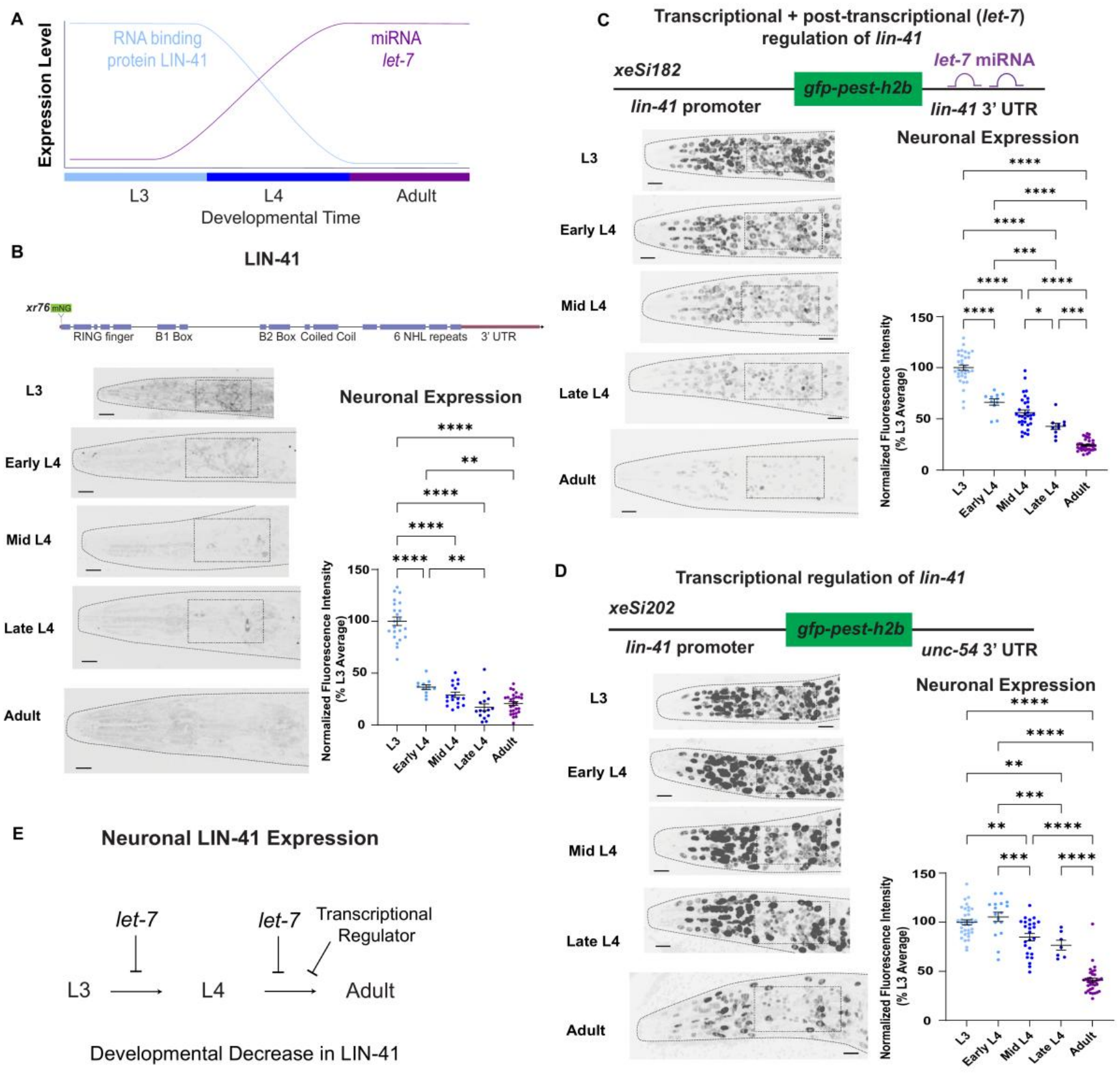
*let-7* Drives Developmental Downregulation of Neuronal LIN-41/TRIM-71 during the Juvenile-to-Adult Transition. **(A)** Schematic illustrating the canonical downregulation of LIN-41 by *let-7* during the L3/L4-to-adult transition. **(B)** Developmental expression pattern of LIN-41 in the *C. elegans* nervous system. Top: schematic of the CRISPR-tagged *lin-41(xr76[mNeonGreen])* knock-in allele. Bottom left: representative images of *C. elegans* head (nerve ring region boxed) at the L3, early L4, mid L4, late L4, and adult stages, showing cytoplasmic expression of mature LIN-41 protein. Right: quantification of LIN-41 expression in the nervous system (head region only), as a percentage of L3 average. Neuronal nuclei were identified using a co-expressed nuclear RFP marker, and GFP fluorescence intensity was quantified within a defined region surrounding each identified nucleus, as shown in Supplementary Figure 1. **(C)** Transcriptional and post-transcriptional (*let-7*-dependent) regulation of neuronal *lin-41* expression. Top: schematic of the *xeSi182* transgene, expressing a GFP::PEST::H2B reporter under the *lin-41* promoter, fused to the *lin-41* 3′ UTR containing *let-7* miRNA binding sites. Bottom left: representative images of *C. elegans* head (nerve ring region boxed) across the L3-to-adult transition, showing nuclear GFP expression. Bottom right: quantification of nuclear GFP expression (head neurons only), measured as in (B), using nuclear RFP co-expression to identify neurons, as shown in Supplementary Figure 1. **(D)** Transcriptional regulation of neuronal *lin-41* expression. Top: schematic of the *xeSi202* transgene, expressing the same GFP::PEST::H2B reporter under the *lin-41* promoter, fused to the *unc-54* 3′ UTR (lacking *let-7* sites). Bottom left and right: as in (C). **(E)** Schematic summary of observed neuronal LIN-41 expression and regulation: across the L3-to-L4 stage transition, *let-7* drives a decline in LIN-41. Across the L4-to-adult transition, *let-7* acts together with additional transcriptional mechanisms to drive a further decline in LIN-41. For B-D, each dot represents one animal, pooled from 3 (B) or 4 (C, D) independent experiments/cohorts; n = 7-35 per stage. Scale Bar, 10 μm. Black bars indicate mean ± SEM. Statistical comparisons by one-way ANOVA with Tukey’s multiple comparisons test; *p < 0.05, **p < 0.01, ***p < 0.001, ****p < 0.0001.

We next asked whether this downregulation of neuronal LIN-41 expression occurs through *let-7*-mediated repression. To test this, we used two reporter constructs, each containing a nuclear GFP::PEST::H2B tag driven by the *lin-41* promoter, paired with either the *lin-41* 3′ UTR (containing *let-7* binding sites) or the *unc-54* 3′ UTR (lacking *let-7* sites) (Fig. 2C, D). Imaging across the L3-to-adult transition, we found that *lin-41* expression showed a stepwise decrease at every successive developmental stage in animals carrying the *let-7*-sensitive *lin-41* 3′ UTR reporter, declining to 24% of L3 levels by adulthood (Fig. 2C). By contrast, in animals carrying the transcriptional-only reporter lacking the *lin-41* 3′ UTR, expression showed no significant change from L3 to early L4, with a significant decrease not emerging until mid L4 and becoming most pronounced by adulthood, where expression declined to 41% of L3 levels (Fig. 2D). This earlier onset and larger magnitude of decline in the *let-7*-sensitive reporter indicates that *let-7*-mediated post-transcriptional repression is the dominant driver of the initial decline in neuronal LIN-41, with an additional, transcriptional mechanism contributing at later stages (Fig. 2E). Together, these results show that *let-7*-mediated downregulation of LIN-41 is also present in the *C. elegans* postmitotic nervous system, coinciding with the onset of adult behavioral features.

### *let-7* -> *lin-41* axis controls behavioral maturation

To test causality, we genetically manipulated *let-7* and *lin-41*. Animals hypomorphic for *let-7* function failed to efficiently downregulate LIN-41 (Fig. 3A),^28^ and retained juvenile-like locomotor behavior into adulthood, with speed, forward and backward behaviors of adult mutant animals resembling those of control juvenile levels (Fig. 3B, Supplementary Fig. 3). Conversely, loss of *lin-41* function caused animals to prematurely display elevated speed and forward locomotion at the L3 stage, reaching levels intermediate between control juvenile and adult animals (Fig. 3C). However, this precocious behavior was not sustained: *lin-41(lf)* mutant adults’ speed and forward locomotion declined significantly below control adult levels, while backward locomotion increased significantly above control adult levels (Fig. 3C, Supplementary Fig. 4). Notably, this reflects a reversal, rather than an acceleration or exaggeration, of the normal developmental trajectory across all three parameters: speed and forward locomotion normally increase from L3 to adulthood in control animals, but instead significantly decreased over this same window in *lin-41(lf)* mutants; conversely, backward locomotion normally decreases from L3 to adulthood in control animals, but instead significantly increased in *lin-41(lf)* mutants (Supplementary Fig. 4). This suggests that *lin-41* loss disrupts the normal trajectory of maturation rather than simply accelerating it uniformly. As LIN-41 is also expressed embryonically, we combined an endogenously tagged *lin-41::aid* allele with ubiquitous TIR1 expression to deplete LIN-41 only during post-embryonic development (L1→L4) (Fig. 3D, Supplementary Fig. 5). This recapitulated the *lin-41(lf)* mutant phenotype: auxin-treated animals showed significant differences in speed and forward locomotion parameters at L4 relative to controls, followed by a significant decline in many parameters by adulthood, falling below control adult values (Fig. 3D, Supplementary Fig. 5). As in the *lin-41(lf)* mutant, this reflected a reversal, rather than an exaggeration, of the normal developmental trajectory across multiple parameters. Speed and forward-motion measures increased from L4 to adulthood in control animals, but instead significantly decreased over this same window in auxin-treated animals (Fig. 3D, Supplementary Fig. 5). Conversely, backward-motion measures decreased from L4 to adulthood in controls, but instead increased in auxin-treated animals (Fig. 3D, Supplementary Fig. 5). Together, these results demonstrate that normal behavioral maturation requires the properly timed decline of LIN-41 downstream of *let-7*. Failure to downregulate LIN-41 prevents animals from ever acquiring mature behavior, while its premature loss drives an early, but unsustained, shift toward mature-like behavior that ultimately reverses by adulthood. Thus, while *let-7* and LIN-41 act as molecularly opposing regulators of this timing, disrupting either one similarly compromises the proper establishment of adult behavior, rather than producing simple mirror-image phenotypes.

**Figure 3.**
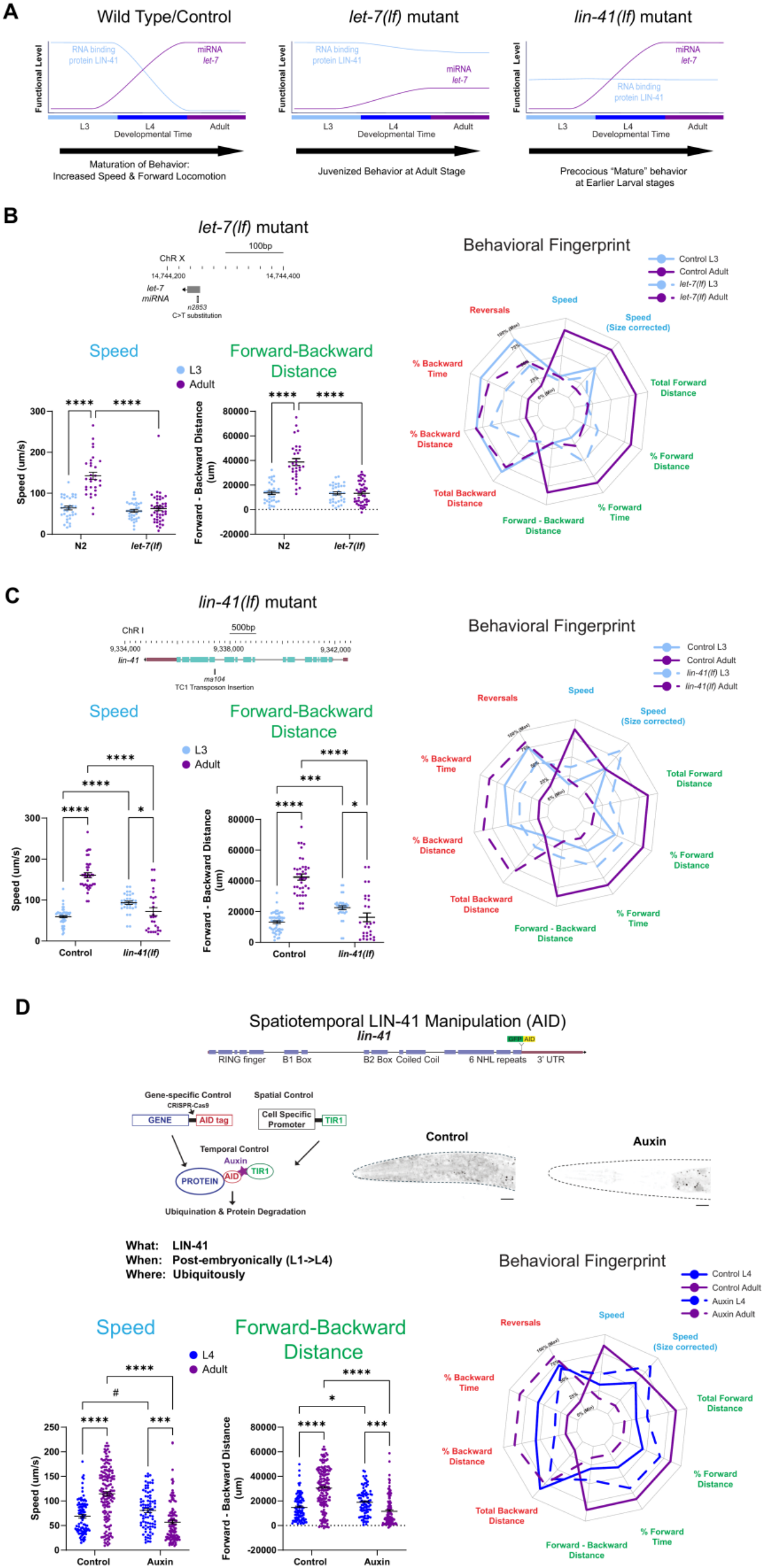
*let-7* and LIN-41 are necessary and sufficient to drive the behavioral maturation program. **(A)** Schematic of LIN-41 (RNA-binding protein) and *let-7* (miRNA) functional levels across development in wild-type/control animals (left), *let-7(lf)* mutants (middle), and *lin-41(lf)* mutants (right), with the expected behavioral consequence indicated below each. **(B)** *let-7(lf)* mutant analysis. Top Left: genomic locus of *let-7* showing the *n2853* C>T substitution. Bottom left: crawling speed and forward-minus-backward distance in control (N2) vs. *let-7(lf)* animals at the L3 and adult stages; additional behavioral parameters are shown in Supplementary Fig. 3. Right: Behavioral fingerprint (radar plot) for control (solid lines) and *let-7(lf)* (dotted lines) at L3 and adult stages. **(C)** *lin-41(lf)* mutant analysis, as in (B), for the *ma104* Tc1 transposon insertion allele. Additional behavioral parameters are shown in Supplementary Fig. 4. **(D)** Spatiotemporal LIN-41 depletion using the auxin-inducible degradation (AID) system. Top: schematic of the endogenously tagged *lin-41::gfp::aid* locus and the gene-specific (CRISPR-tagged AID degron), spatial (cell-specific TIR1 promoter), and temporal (auxin exposure) control scheme, with representative images of control and auxin-treated animals showing depletion of GFP::AID-tagged LIN-41. LIN-41 was depleted post-embryonically (L1->L4) ubiquitously. Bottom Left: Speed and forward-minus-backward distance are shown for control vs. auxin-treated animals at L4 and adult stages. Bottom right: Behavioral fingerprint at right. Scale bars, 10 μm. Additional behavioral parameters are shown in Supplementary Fig. 5. For all scatter plots: each dot represents one animal. 3B: n = 30-44 per group, pooled from 2 independent experiments; 3C: n = 28-52 per group, pooled from 4 independent experiments; 3D: n = 84-156 per group, pooled from 4 independent experiments. Black bars indicate mean ± SEM. Statistical comparisons by two-way ANOVA with Holm-Šídák’s multiple comparisons test; #0.05<p<0.1, *p < 0.05, ***p < 0.001, ****p < 0.0001. Radar plots show group means for each parameter normalized to 0-100% (min-max) across all conditions shown.

### The AIB interneuron is a site of *let-7*→LIN-41 action driving behavioral maturation

The interneuron AIB integrates sensory input and promotes the switch to backward locomotion by signaling onto the command interneurons that drive reversals (Fig. 4A).^29,30^ Given that forward and backward locomotion are precisely the parameters that mature across the juvenile-to-adult transition (Fig. 1, 3), we asked whether AIB itself undergoes developmental changes in its function, whether LIN-41 expression within AIB is developmentally regulated, and whether preventing LIN-41 downregulation specifically in AIB is sufficient to block the normal maturation of these locomotor parameters.

**Figure 4.**
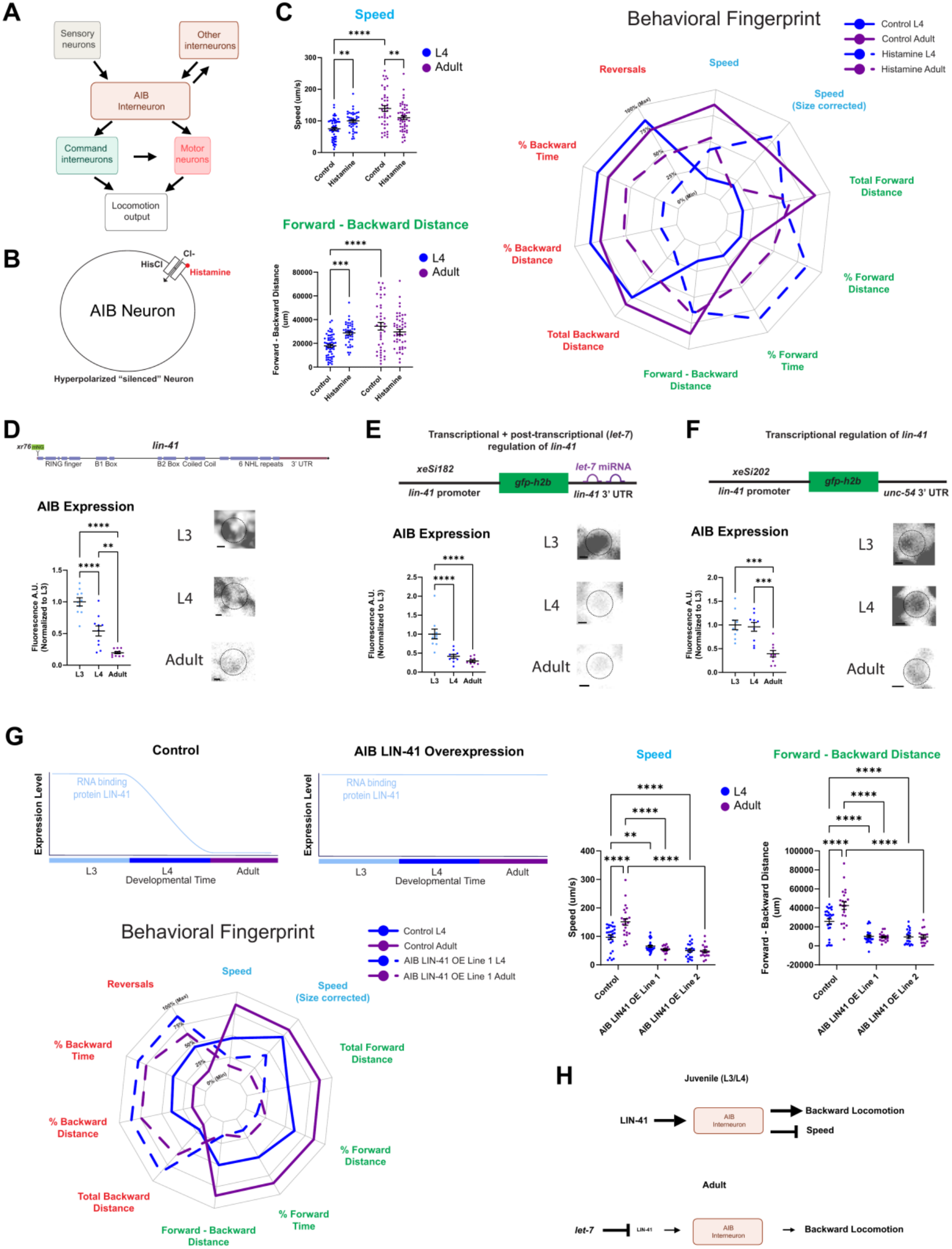
The AIB interneuron is a site of *let-7*→LIN-41 action controlling behavioral maturation. **(A)** Schematic of the locomotor circuit positioning AIB as a first-layer interneuron: AIB integrates input from sensory neurons and other interneurons and signals onto the command interneurons and motor neurons that drive locomotion output, including the forward-backward switch. **(B)** Strategy for acute, reversible AIB silencing using the histamine-gated chloride channel HisCl1. Histamine application hyperpolarizes and silences AIB-expressing neurons. **(C)** Behavioral consequence of AIB silencing. Left: Speed and forward-backward distance in control vs. histamine-treated animals at L4 (navy blue) and adult (purple) stages. Right: Behavioral fingerprint (radar plot) for control (solid lines) and histamine-silenced (dotted lines) animals at each stage (right). Additional behavioral parameters are shown in Supplementary Fig. 6. **(D)** Endogenous LIN-41 protein expression in AIB across development. Top: schematic of the endogenously tagged *lin-41(xr76[mNeonGreen])* locus. Bottom left: quantification of AIB fluorescence at L3, L4, and adult stages, normalized to L3. Bottom right: representative images of the AIB neuronal cell body (dotted outline). **(E)** Combined transcriptional and post-transcriptional reporter for *lin-41*. Top: single-copy transgene (*xeSi182*) expressing *gfp-h2b* under the *lin-41* promoter, fused to the endogenous *lin-41* 3’UTR containing *let-7* miRNA binding sites. Bottom left: quantification of AIB fluorescence across development, normalized to L3. Bottom right: representative images of the AIB neuronal cell body (dotted outline). **(F)** Transcriptional reporter for *lin-41*. Top: single-copy transgene (*xeSi202*) expressing *gfp-h2b* under the *lin-41* promoter (*unc-54* 3’UTR, lacking *let-7* target sites). Bottom left: quantification of AIB fluorescence across development, normalized to L3. Bottom right: representative images of the AIB neuronal cell body (dotted outline). **(G)** AIB-specific LIN-41 overexpression. Top Left: schematic showing that, unlike the normal developmental decline in LIN-41 (Control), transgenic LIN-41 overexpression in AIB prevents this downregulation across development. Top right: speed and forward-backward distance in control vs. two independent AIB LIN-41-overexpressing lines at L4 and adult stages. Bottom left: behavioral fingerprint for control vs. AIB LIN-41 overexpression Line 1 at L4 and adult stages. Additional behavioral parameters are shown in Supplementary Fig. 7. **(H)** Model: during the juvenile (L3/L4) period, LIN-41 in AIB promotes backward locomotion and suppresses speed. In adulthood, *let-7*-mediated repression of LIN-41 relieves this suppression, resulting in a reduced contribution of AIB to backward locomotion. For all scatter plots: each dot represents one animal (C-G); 4C: n=41-56 per group, pooled from 2 independent experiments; 4D: n=10 per group; 4E: n=10 per group; 4F; n=9-10 per group; 4G: n = 8-28 per group. Black bars indicate mean ± SEM. Statistical comparisons by two-way ANOVA with Holm-Šídák’s multiple comparisons test; **p < 0.01, ***p < 0.001, ****p < 0.0001. Radar plots show group means for each parameter normalized to 0-100% (min-max) across all conditions shown. Scale bars for D, E, F, 1 μm.

To test whether AIB’s contribution to locomotor behavior changes across development, we acutely silenced AIB using the histamine-gated chloride channel HisCl1^31^ (Fig. 4B) and compared behavior at L4 and adult stages. Silencing AIB had markedly different consequences depending on developmental stage. At L4, histamine-treated animals showed a precocious, adult-like increase in speed and forward locomotion parameters relative to control L4 animals, while backward locomotion parameters were also sharply reduced (Fig. 4C, Supplementary Fig. 6). In adults, however, AIB silencing significantly *reduced* speed relative to control adults, with forward locomotion parameters mostly not changed (Fig. 4C, Supplementary Fig. 6). AIB silencing was able to reduce several backward locomotion parameters in adult animals although to a lesser extent when compared to L4 animals (Fig. 4C, Supplementary Fig. 6). These results indicate that AIB undergoes a developmental change in function, with a much stronger role in driving backward movement and suppressing forward movement at the L4 stage compared to adult, and a switch in the direction of regulation of speed at the two stages (suppressing speed at the L4 stage while promoting it at the adult stage) (Fig. 4H).

As LIN-41 expression is developmentally regulated in the postmitotic nervous system (Fig. 2), we next asked whether LIN-41 expression within AIB is itself developmentally regulated. Using the same endogenously tagged *lin-41(mNeonGreen)* reporter paired with a specific AIB marker, we found that LIN-41 protein in AIB declined progressively across L3 to adult transitions (Fig. 4D). A reporter bearing the same *lin-41* promoter fused to the endogenous 3’ UTR (including *let-7* binding sites) recapitulated the early L3-to-L4 decline seen for the endogenous protein (Fig. 4E). A purely transcriptional reporter lacking *let-7* target sites, by contrast, showed no change in AIB expression between L3 and L4, declining only by adulthood (Fig. 4F). Together, these results indicate that the earliest decline in AIB LIN-41 is driven primarily by *let-7*-mediated post-transcriptional repression, with transcriptional downregulation contributing at a later stage, similar to LIN-41 regulation in the rest of the postmitotic nervous system.

To test whether the developmental decline in AIB LIN-41 is sufficient to drive the behavioral maturation program, we generated transgenic animals overexpressing LIN-41 specifically in AIB, preventing its normal downregulation across development (Fig. 4G). Across two independent overexpression lines, these animals failed to show the normal L4-to-adult increase in speed/forward locomotion parameters and decrease in backward locomotion parameters seen in controls, instead remaining at juvenile levels into adulthood (Fig. 4G, Supplementary Fig. 7), a “juvenization” phenotype similar to that of *let-7(lf)* mutants (Fig. 3B). This confirms that sustained LIN-41 expression in AIB alone is sufficient to block the normal maturation of these locomotor parameters. Together with the *let-7* and *lin-41* loss-of-function data (Fig. 3), these results support a model in which developmental downregulation of LIN-41 within AIB is a key node through which the *let-7*→LIN-41 axis drives the transition from juvenile to adult locomotor behavior (Fig. 4H).

### LIN-41-regulated adhesion molecule in AIB neurons

To uncover downstream effectors of the *let-7*→LIN-41 axis in the AIB interneuron, we profiled the AIB transcriptome across development using cell-type-specific nuclear tagging and immunoprecipitation (INTACT) (Fig. 5A).^20,32^ AIB-specific genes, defined independently using the CeNGEN single-cell expression atlas,^33^ were significantly enriched in IP relative to Input samples, confirming the specificity of this approach (Fig. 5B, C). Genes most strongly enriched in our IP samples corresponded closely to this independently defined CeNGEN AIB gene set (Fig. 5C), providing further validation that our approach successfully captures the AIB transcriptome. Comparing IP-enriched transcripts across the L3, L4, and adult stages, we found many developmentally dynamic genes changed across the juvenile-to-adult transition (Fig. 5D, Supplementary Table 2), consistent with the L3-to-adult window during which behavioral maturation occurs (Fig. 1, 3). Among these dynamically regulated genes (Fig. 5E), we reasoned that developmental remodeling of AIB’s synaptic connectivity could underlie its changing behavioral contribution, and so focused on genes encoding cell-adhesion molecules among these candidates. This led us to *cdh-5*, whose expression significantly decreased across the juvenile-to-adult transition, with the largest drop occurring by adulthood (Fig. 5F).

**Figure 5.**
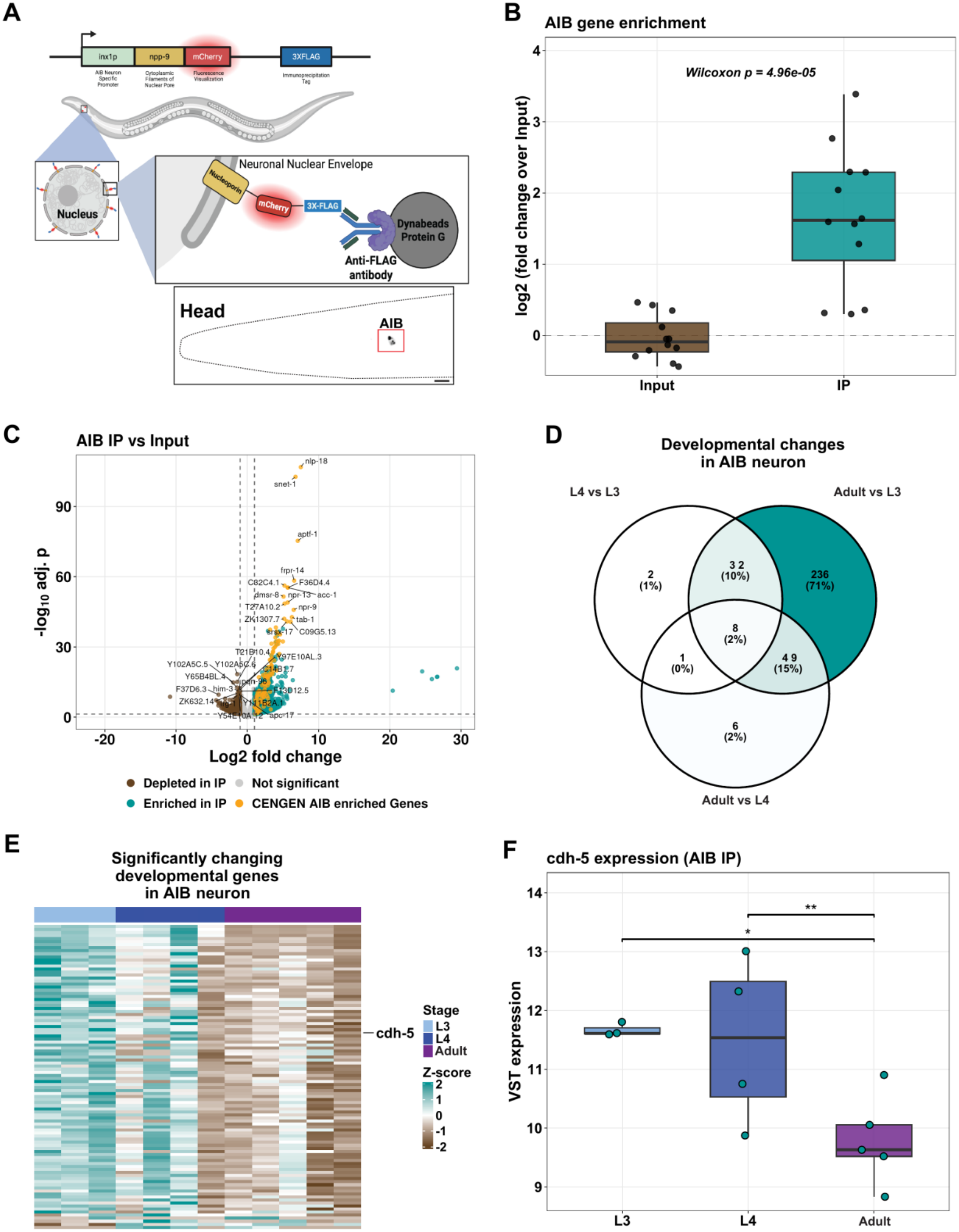
Cell-type-specific transcriptomic profiling of AIB identifies *cdh-5* as a developmentally dynamic adhesion molecule. **(A)** Strategy for AIB-specific nuclear tagging and immunoprecipitation (INTACT). Top: the *inx-1* promoter (AIB-specific) drives expression of *npp-9* (a nuclear pore component) fused to mCherry and a 3×FLAG tag, labeling the AIB neuronal nuclear envelope. Bottom: AIB nuclei were immunoprecipitated from dissociated worm lysates using an anti-FLAG antibody conjugated to Protein G Dynabeads. Inset: schematic of the worm head with the AIB neuron (boxed) indicated. Scale bar, 10 μm. **(B)** Validation of AIB-specific enrichment. Log2 fold change in normalized counts mapping to CeNGEN AIB-specific marker genes, for individual Input and IP samples relative to the global mean across all Input samples, pooled across L3, L4, and adult stages. Wilcoxon p = 4.96 × 10⁻⁵. **(C)** Volcano plot of differential gene expression between AIB-IP and Input samples. Genes are colored by category: depleted in IP (brown), not significant (gray), enriched in IP (teal), and genes independently identified as AIB-enriched by CeNGEN (orange). Select genes are labeled. **(D)** Venn diagram showing the overlap of significantly changing genes (padj < 0.05, |log2FC| > 1) among pairwise developmental comparisons (L4 vs. L3, Adult vs. L3, Adult vs. L4) within the top 500 IP-enriched genes. **(E)** Heatmap of z-scored expression for significantly changing developmental genes across individual L3, L4, and Adult IP samples; the row corresponding to *cdh-5* is indicated. **(F)** *cdh-5* expression (VST-normalized counts) across L3, L4, and Adult IP samples. Asterisks indicate pairwise DESeq2 Wald test contrasts within IP samples; padj < 0.05. Each dot in (C) and (F) represents one biological replicate; n = 6 (3 each for Input and IP samples) for L3, 8 (4 each) for L4, and 10 (5 each) for Adult stages, respectively. Statistical comparisons in (F) by pairwise DESeq2 Wald tests within IP samples; *p < 0.05, **p < 0.01.

We wanted to confirm *cdh-5* was developmentally downregulated during the L3-to-adult transition, as identified in the AIB transcriptomics data (Fig. 5F). Using a T2A::GFP::H2B reporter, we confirmed *cdh-5* is expressed in AIB, as well as in pharyngeal muscle, and sharply decreases during the juvenile-to-adult transition (Fig. 6A), consistent with a recent nervous-system-wide cadherin expression atlas that independently reported *cdh-5* expression restricted to AIB neurons.^34^ Because *cdh-5* expression follows the same developmental trajectory as the LIN-41/*let-7* axis, we asked whether this decline is directed by this axis. We crossed the *cdh-5* reporter into the same *lin-41* and *let-7* mutants previously used (Fig. 3). *lin-41(lf)* animals showed significantly and trending reduced *cdh-5* expression at the L3 (p<0.0001) and L4 (p=0.058) stage, respectively, compared to control animals, with expression declining further by adulthood to control levels (Fig. 6B). This suggests that LIN-41 is required to sustain the normally high juvenile (L3 and L4) levels of *cdh-5*. Although *cdh-5* expression is already reduced in *lin-41(lf)* animals at L3 and L4, it declines even further between L4 and adulthood in these mutants, ultimately converging with control adult levels. This additional late-stage decline could reflect incomplete loss of function in the hypomorphic *lin-41(ma104)* allele, with any residual LIN-41 activity itself being subject to normal developmental downregulation, or a separate, *lin-41*-independent mechanism acting specifically during this later window. In *let-7(lf)* animals, *cdh-5* expression remained elevated through the L4 (p=0.14) and adult (p=0.09) stages compared to control animals. In contrast to the significant decrease in *cdh-5* expression during the L3→L4→adult transitions observed in control animals, *let-7(lf)* animals only showed a significant but more modest decrease in *cdh-5* expression between L4 and adulthood (Fig. 6C). This indicates that *let-7* is at least partially responsible for the developmental decline in *cdh-5* expression. Together, these findings indicate that the *let-7*→LIN-41 axis contributes to the developmental downregulation of *cdh-5* during the juvenile-to-adult transition.

**Figure 6.**
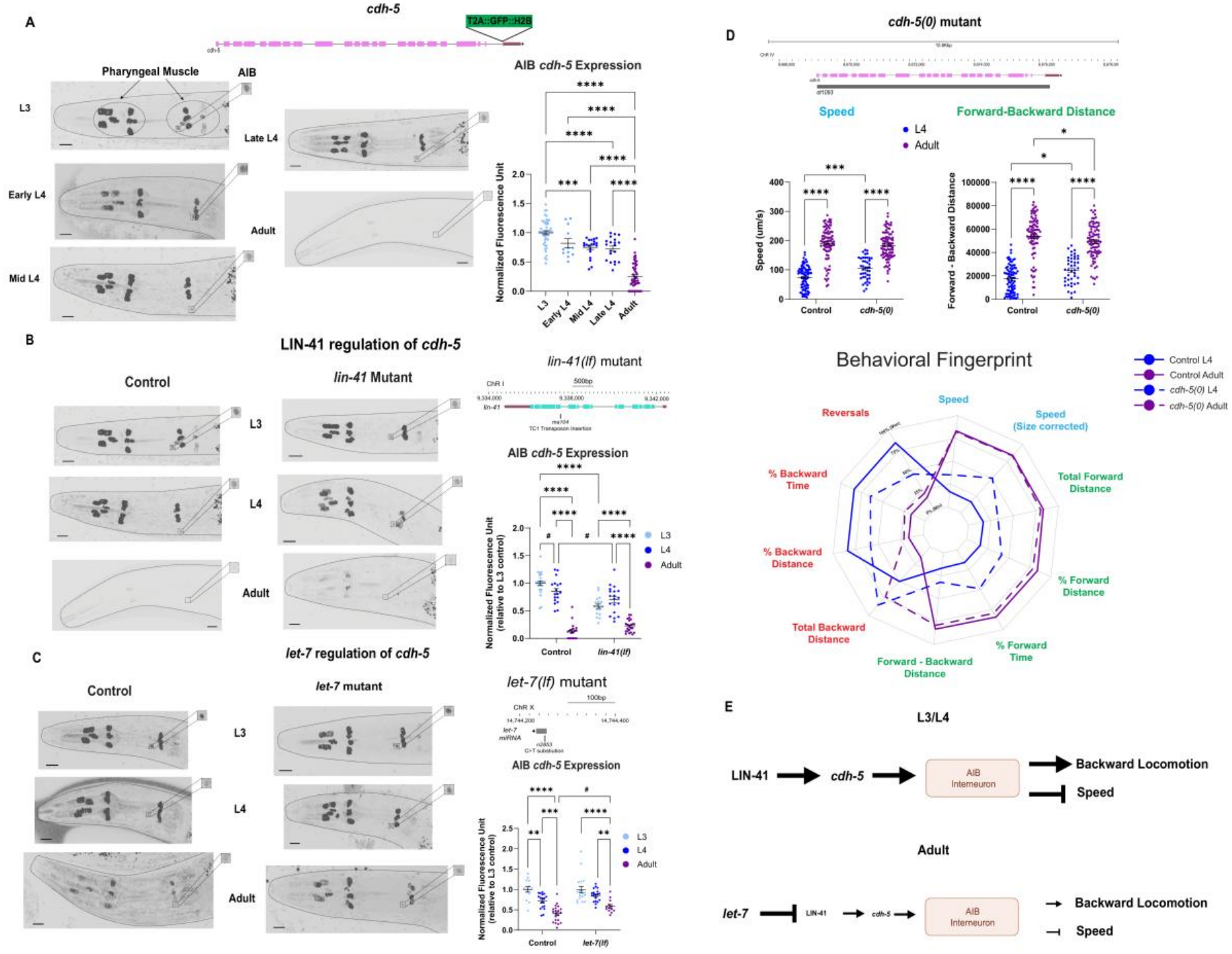
AIB-Specific *cdh-5* is Developmentally Regulated by LIN-41/*let-7* and Contributes to the Maturation of Locomotor Behavior. **(A)** Developmental expression pattern of *cdh-5*. Top: schematic of the CRISPR-engineered T2A::GFP::H2B knock-in reporter. Bottom left: representative images of animals with the pharyngeal muscle circled and the AIB neuron boxed and zoomed (top right insets) during the L3, early L4, mid L4, late L4, and adult stages, showing nuclear GFP expression of the H2B tag. Bottom right: quantification of nuclear GFP expression only in AIB, measured by overlapping nuclear RFP expression as a relative measure of *cdh-5* expression. **(B, C)** Examining the role of the LIN-41/*let-7* axis in regulating *cdh-5* expression. The same GFP reporter strain from (A) was used in (B, C). Top right: schematics of the *lin-41* (B) and *let-7* (C) mutant alleles crossed into the GFP reporter. Left: representative images of animals with the AIB neuron boxed and zoomed, in control vs. the respective mutant, during the L3, L4, and adult stages. Bottom right: quantification of nuclear GFP expression in AIB in control vs. mutant animals, measured as in (A). **(D)** *cdh-5* knockout animals display precocious maturation of locomotor behavior. Top: schematic of the complete deletion allele used for locomotor tracking. Bottom: speed and forward-backward distance in wild-type vs. *cdh-5* mutant animals at the L4 (navy blue) and adult (purple) stages. Right: behavioral fingerprint (radar plot) summarizing locomotor parameters (0-100%, min-max scaled) across L4 and adult animals in wild-type (solid) and *cdh-5* mutants (dotted). **(E)** Schematic summary of *cdh-5* regulation and its contribution to downstream behavioral maturation. For (A-D), each dot represents one animal. 6A: n=46-52 (L4 subdivided further in early[12], mid[20] and late[20] sub stages), pooled from 5 independent experiments; 6B: n=18-22, pooled from 2 independent experiments; 6C: n=14-19, pooled from 2 independent experiments; 6D: n=42-105, pooled from 3 independent experiments. Black bars indicate mean ± SEM. Statistical comparisons by two-way ANOVA with Tukey’s (A) or Holm-Šídák’s (B-D) multiple comparisons test; #0.05<p<0.1, *p<0.05, **p < 0.01, ***p < 0.001, ****p < 0.0001.

We next asked whether loss of this cadherin is sufficient to drive precocious behavioral maturation, as seen in the *lin-41* and *let-7* mutants. *cdh-5* null mutants showed earlier maturation of speed and forward-backward distance (Fig. 6D). This precocious phenotype extended broadly across the behavioral repertoire: *cdh-5(0)* animals showed similar precocious shifts evident across other speed, forward- and backward-motion parameters (Supplementary Fig. 8). Unlike *lin-41(lf)* and *let-7(lf)* mutants, which showed a subsequent decline below control adult levels, *cdh-5(0)* adults largely reached or approached normal control-adult values across most parameters (Fig. 6D, Supplementary Fig. 8), suggesting that *cdh-5* loss principally accelerates the onset of maturation without reproducing the later breakdown seen upon loss of the upstream *let-7*→LIN-41 axis. Although *cdh-5(0)* animals did not fully recapitulate the *let-7/lin-41* mutant phenotypes, these findings indicate that *cdh-5* downregulation contributes at least partially to the maturation of locomotor behavior (Fig. 6E).

### Remodeling of AIB connectivity

To examine how the *let-7*/LIN-41/*cdh-5* axis shapes mature circuit output, we focused on AVA, the command interneuron with the most direct and well-characterized role in driving backward locomotion,^29^ as a readout of reversal circuit activity downstream of AIB. We note that AIB’s anatomically dominant postsynaptic partners are RIM rather than AVA, and that *C. elegans* synapses are frequently polyadic; we therefore interpret presynaptic marker intensity in this region as a measure of AIB output in the AIB-AVA neighborhood rather than confirmed evidence of an exclusive AIB-AVA synapse (see Discussion). Using the presynaptic marker CLA-1::GFP^35^ expressed in AIB, we quantified AIB presynaptic puncta intensity, in proximity to AVA neuronal marker, across development (Fig. 7A). In wild-type animals, presynaptic puncta intensity significantly decreased between L3 and L4 and remained stable thereafter (Fig. 7A, B). Both *lin-41(lf)* and *cdh-5(0)* mutants showed precocious adult-like and significantly reduced AIB presynaptic puncta intensity in this region already at the L3 stage relative to wild-type L3, with *cdh-5* mutants showing a milder effect than *lin-41* mutants (Fig. 7B). This developmental and genetic regulation was specific to presynaptic puncta intensity rather than synapse number, as the number of AIB-AVA CLA-1::GFP puncta per animal did not differ significantly across developmental stage or genotype (Supplementary Fig. 9). Together, these results indicate that premature loss of LIN-41 or *cdh-5* is sufficient to drive early structural remodeling of AIB’s presynaptic output, providing a mechanistic link between the molecular regulation of *cdh-5* and circuit-level connectivity changes during maturation.

**Figure 7.**
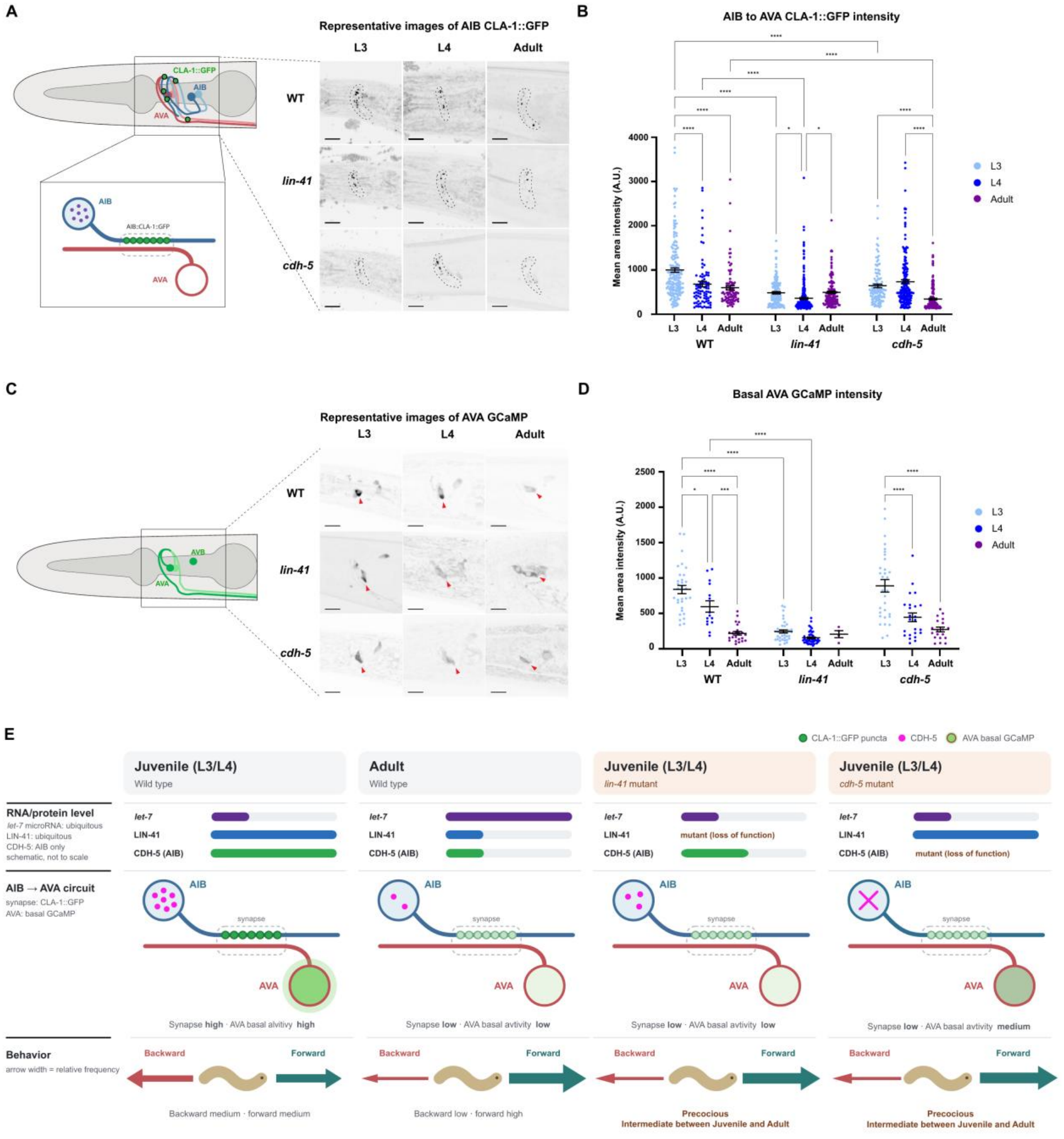
LIN-41 and CDH-5 Regulate the Developmental Decrease of AIB-AVA Synaptic Strength and AVA Basal Activity. **(A)** Top Left: schematic of the *C. elegans* head showing the AIB (blue) and AVA (red) neurons and presynaptic CLA-1::GFP puncta (green) expressed in AIB. Top Right: enlarged schematic of the AIB-AVA apposition region. Bottom: representative images of AIB CLA-1::GFP in wild-type animals at the L3, L4, and adult stages. Dashed lines outline the AIB-AVA apposition region. Anterior is to the left. Scale bars, 10 μm. **(B)** Quantification of CLA-1::GFP mean area intensity at the AIB-AVA neighborhood in wild-type, *lin-41(ma104)*, and *cdh-5(ot1093)* animals at the L3, L4, and Adult stages. Each dot represents one punctum. n = 83 to 300 animals per group from 3 independent experiments. **(C)** Top: schematic of the *C. elegans* head showing AVA neurons expressing GCaMP6s under the *twk-40* promoter. Bottom: representative images of AVA GCaMP fluorescence at the L3, early L4 (eL4), mid-L4 (mL4), and adult stages. Yellow arrowheads indicate the AVA cell body. All images were acquired and displayed with identical settings. Scale bars, 10 μm. **(D)** Quantification of basal AVA GCaMP mean area intensity in wild-type, *lin-41(ma104)*, and *cdh-5(ot1093)* animals at the stages shown in (C). Each dot represents one animal. n = 4-42 animals per group. **(E)** Schematic model summarizing the results. In wild-type juvenile animals, low *let-7* and high LIN-41 and CDH-5 levels are associated with strong AIB presynaptic output in the AIB-AVA region, high basal AVA activity, and more frequent backward movements. In adults, these are reduced and forward locomotion predominates. Loss of *lin-41* or *cdh-5* causes precocious synapses and behavior, intermediate of juvenile and adult phenotypes. Protein levels are schematic and not to scale; LIN-41 is expressed ubiquitously, and CDH-5 is shown in AIB only. Arrow size indicates the relative frequency of forward and backward locomotion. Data are presented as mean ± SEM. Statistical significance was determined by one-way ANOVA with Tukey’s multiple-comparisons correction. *p < 0.05; ***p < 0.001; ****p < 0.0001.

To determine whether this structural remodeling is accompanied by functional consequences downstream, we measured basal AVA activity using GCaMP6s imaging. In wild-type animals, basal AVA activity significantly declined across the juvenile to adult transition (Fig. 7C, D), coinciding with the same developmental window in which AIB’s presynaptic output in this region is remodeled. *lin-41(lf)* animals showed a precocious reduction in AVA activity, with L3 levels already significantly below wild-type L3 and remaining low through L4 and adulthood (Fig. 7D), directly mirroring the precocious loss of AIB presynaptic puncta intensity in this mutant (Fig. 7B). *cdh-5(0)* animals showed a different developmental AVA signature than *lin-41(lf)* animals. Instead of the already low L3 state seen in *lin-41(lf)* animals, *cdh-5(0)* animals show an accelerated/more dramatic decrease across the L3-to-L4 window that remained low into adulthood (Fig. 7D), consistent with *cdh-5* acting as a partial, not sole, effector of LIN-41 in the maturation of circuit and behavior. Together, these results support a model in which LIN-41/*let-7*-dependent regulation of *cdh-5* contributes to the structural remodeling of AIB’s synaptic output, the developmental maturation of AVA activity, and the behavioral maturation to forward-biased locomotion (Fig. 7E).

## DISCUSSION

Our results trace the developmental maturation of *C. elegans* locomotor behavior from conserved heterochronic timers down to a specific circuit, identifying a pathway in which *let-7*-mediated downregulation of LIN-41 within the AIB interneuron controls expression of the cadherin *cdh-5*, which in turn shapes AIB’s synaptic outputs and the maturation of downstream circuit activity.

### A cell-intrinsic, non-hormonal timer for behavioral maturation

In mammals, the transition from juvenile to adult behavior is understood largely through the hypothalamic-pituitary-gonadal axis: a central developmental clock triggers GnRH release, gonadal steroid secretion, and steroid-dependent remodeling of behaviorally relevant circuits.^6,7^ Our findings show that a molecularly defined, cell-autonomous timer, requiring no gonad, no circulating hormone, and acting within a single identified interneuron, is sufficient to time an analogous behavioral transition in *C. elegans*. This does not rule out a role for systemic signals in this species. *C. elegans* has its own steroid-like signaling through the nuclear hormone receptor DAF-12,^36^ which, when bound to its dafachronic acid ligands, activates transcription of let-7-family miRNAs as part of a feedback circuit that couples environmental conditions to developmental timing.^37,38^ However, in the present study, we show that a heterochronic, RNA-binding-protein-based timer acting locally within a neuron can, on its own, drive a coordinated behavioral maturation program. Given that the human ortholog of *lin-28*, immediately upstream of *let-7*, is among the strongest genetic determinants of pubertal timing itself,^26,27^ and Lin28/let-7 manipulation is sufficient to shift pubertal timing in mice,^39^ it is plausible that *lin-28*/*let-7*-family regulation contributes to behavioral maturation in vertebrates through mechanisms not purely downstream of gonadal steroid signaling. Indeed, the Lin28-to-*let-7* switch itself occurs within the hypothalamic regions that house the GnRH pulse generator, declining sharply across the same postnatal window that precedes puberty onset.^40^ Direct hypothalamic administration of Lin28b is sufficient to stimulate synthesis of dynorphin, an inhibitor of GnRH neurons,^40^ raising the possibility that this cell-intrinsic miRNA switch contributes not merely in parallel to hormonal timing, but as a component of the mechanism that sets the precise developmental timing of hormone release itself. This conservation extends to the Makorin gene family: heterologous expression of human MKRN3 in *C. elegans* delays aspects of sexual maturation, and the *C. elegans* Makorin ortholog *lep-2* independently schedules nervous system maturation by destabilizing LIN-28, the conserved upstream regulator of *let-7* biogenesis,^25^ suggesting that Makorin-family regulation of this pathway is conserved across this evolutionary distance. Notably, however, the causal relationship between this axis and reproductive maturation in mammals is considerably less clean than the one we establish here: puberty onset is thought to require the coordinated release of several independent brakes, including the imprinted repressor MKRN3 and Polycomb-mediated silencing of *Kiss1*, rather than a single dominant switch. ^41,42^

### Loss of *lin-41* accelerates behavioral maturation but does not simply advance it on a normal timeline

*lin-41(lf)* and post-embryonic AID-depleted animals displayed precociously elevated speed and forward bias at earlier larval stages, but this behavior was not sustained. By adulthood, these parameters fell below wild-type adult levels. We consider two, non-exclusive explanations. First, this may reflect premature, maladaptive circuit remodeling. If LIN-41 loss triggers premature *cdh-5*-dependent remodeling of the AIB-AVA synapse, this may produce structural changes at a stage when the rest of the circuit is not yet prepared to support them, compromising the mature circuit’s output rather than simply reaching it early. Second, this may instead, or in addition, reflect systemic developmental miscoordination: whole-animal loss of LIN-41 removes it from all tissues simultaneously, including muscle, which itself matures across this same window, and precocious neural maturation occurring out of step with peripheral maturation could independently degrade locomotor output. Because our attempts to deplete LIN-41 selectively within neurons or AIB alone were not technically successful, we cannot currently distinguish these explanations.

This same pattern may explain a puzzling result in mice: loss of *Lin28b* and gain of *let-7* function should, naively, have opposite effects, since *let-7* normally acts downstream of and in opposition to Lin28; yet both delay puberty.^39^ Our results suggest a simple resolution. Looking only at the adult endpoint, *let-7(lf)* and *lin-41(lf)* worms also look similar to each other, even though they arrive there differently: *let-7(lf)* never matures, while *lin-41(lf)* matures early and then regresses, as shown above. The mouse studies assessed puberty using a single, irreversible event (vaginal opening or preputial separation) rather than a continuously trackable trajectory, so a similar early, transient effect would not have been detectable even if one had occurred.

### From a repressor of maturation to a cell-adhesion effector

Identifying *cdh-5* downstream of LIN-41 gives this pathway a concrete molecular handle: LIN-41 is an RNA-binding protein acting largely through post-transcriptional repression, and one of its relevant effector in AIB is a cadherin, a classical mediator of synaptic specificity and connectivity.^43^ Previous work have demonstrated that disruption of cadherins can lead to defects in nervous system maturation.^44^ Beyond specifying synaptic connectivity, cadherin-catenin complexes are known to directly couple the structural assembly of a synapse to its physiological output, regulating both the stabilization of synaptic contacts and the strength of the transmission they support.^45^ Our finding that *cdh-5* loss reduces both AIB presynaptic puncta intensity and downstream AVA activity is consistent with this structural-functional coupling. *cdh-5* may act at the single mechanistic step of synapse assembly, with the reduction in AVA activity following as a direct physiological consequence of fewer or weaker AIB-AVA contacts. The observation that the behavioral phenotype of *cdh-5(lf)* animals not fully recapitulating *lin-41/let-7* mutants (Fig. 6D), suggests that *cdh-5* is a partial, not sole, LIN-41 effector in AIB; other targets, or LIN-41 function in additional neurons, likely also contribute.

### LIN-41 regulation of *cdh-5* is likely indirect

LIN-41 is an RNA-binding protein, and the direct physiological mRNA targets identified for it in somatic cells to date are all transcription factors or cofactors, not structural or cell-adhesion genes themselves.^46^ This suggests that LIN-41 most likely does not bind and repress *cdh-5* mRNA directly, but instead acts through an intermediate transcription factor that in turn regulates *cdh-5* expression, analogous to the logic by which LIN-41 controls the male-specific AIM neurotransmitter switch not directly, but through translational repression of the transcription factor *lin-29*.^21^ *lin-29* itself is an unlikely candidate for this role in AIB: its neuronal expression is restricted to males, with no neuronal expression detected in the head or tail of hermaphrodites.^21^ The same study showed that two further LIN-41 targets, *mab-3* and *dmd-3*, also show male-specific neuronal expression timed to the L4 stage, with *dmd-3* in particular driving the male-specific differentiation of the PHC neuron into a hub neuron required for male mating behavior.^47^ The fourth characterized target, *mab-10*, is expressed in the hermaphrodite nervous system. However, *mab-10* mutants did not show altered behavioral maturation in our locomotor assays (data not shown), indicating that *mab-10* itself is not the relevant intermediate for *cdh-5* regulation in AIB. Together, these observations indicate that if an analogous transcription-factor relay operates downstream of LIN-41 in AIB, it is likely a distinct, as-yet-unidentified intermediate rather than any of the four previously characterized LIN-41 targets. Consistent with this, *in silico* folding analysis of the *cdh-5* UTRs did not identify a credible LIN-41 Response Element in any annotated transcript isoform (data not shown), further supporting an indirect mode of regulation. Identifying this intermediate, and determining whether LIN-41 acts through a single shared effector across neuron types or deploys distinct, cell-type-specific transcription factors at each site of action, is an important direction for future work.

### Interpreting presynaptic marker intensity in the AIB-AVA region

Two further features of AIB’s anatomical output affect how precisely we can attribute CLA-1::GFP measurements to AVA specifically. First, electron microscopy reconstructions indicate that AIB’s most heavily weighted postsynaptic partners are RIM and AVB, with comparatively sparser direct output onto AVA.^48^ Second, *C. elegans* chemical synapses are frequently polyadic, with a single presynaptic density apposed by more than one postsynaptic process simultaneously.^48^ A given AIB CLA-1::GFP punctum in this region therefore need not represent a release site dedicated exclusively to AVA; the same site could plausibly contact RIM and/or AVB at once. We attempted to resolve this more directly using GRASP (GFP Reconstitution Across Synaptic Partners) between AIB and AVA,^49^ but were unable to obtain a reliable signal with this approach. We consider the anatomical ambiguity consistent with, rather than contradictory to, our model. RIM is directly postsynaptic to AIB and is coupled to AVA through both gap junctions and chemical synapses within the command interneuron circuit driving reversals,^30^ so developmental remodeling of a shared AIB release site could plausibly affect AVA input both directly and via an AIB→RIM→AVA relay simultaneously. The precocious decline in AVA activity we observe in both *lin-41(lf)* and *cdh-5(lf)* mutants, paralleling their precocious loss of this presynaptic signal (see below), supports a functional coupling between the two measures, even though it does not resolve whether the underlying release site is exclusively AVA-directed or shared with RIM and/or AVB as discussed above.

### A single circuit node can carry an organism-level developmental signal

AVA, a command interneuron with broad influence over backward locomotion,^29^ shows a sharp, decline in basal activity between juvenile and adult stages (Fig. 7D), coinciding with the same window in which AIB’s presynaptic output in this region is remodeled (Fig. 7B). Supporting a causal relationship between these two events, both *lin-41(lf)* and *cdh-5(lf)* mutants, which show precocious loss of AIB presynaptic puncta intensity (Fig. 7B), also show a precocious decline in AVA activity, occurring ahead of the normal developmental schedule in step with this structural phenotype (Fig. 7). This links a defined circuit node to a specific behavioral parameter that we independently established to mature across this window (Fig. 1), and, with the anatomical caveats above in mind, illustrates how a developmental timing pathway can be followed from a microRNA to a cell-adhesion molecule to a presynaptic region to a command neuron’s activity to a measurable behavior.

### Limitations

We were unable to directly test whether LIN-41 loss specifically within AIB, or within the nervous system generally, is necessary for behavioral maturation, since cell/tissue-specific AID depletion did not yield confirmable knockdown. This limits our identification of AIB as a site of LIN-41 action to a sufficiency argument (Fig. 4G) together with converging *cdh-5*/connectivity evidence (Fig. 5-7), rather than direct cell-autonomous loss-of-function evidence. It also prevents us from distinguishing AIB-intrinsic circuit dysregulation from systemic developmental miscoordination as the explanation for the *lin-41(lf)* behavioral phenotype (see above). Separately, we lack direct evidence that the measured signal in the AIB-AVA region reflects a direct and exclusive release site rather than one shared with RIM and/or AVB, which limits how precisely we can attribute the observed connectivity changes to AIB’s output onto AVA specifically. Finally, our model (Fig. 7E) proposes that LIN-41/*cdh-5*-dependent remodeling of AIB’s presynaptic output drives the developmental change in AVA activity. Supporting this, both *lin-41(lf)* and *cdh-5(lf)* mutants show a precocious decline in AVA activity that parallels their precocious loss of AIB presynaptic puncta intensity (Fig. 7B, 7D). However, this parallel timing does not, on its own, establish that the structural change directly drives the functional one, as opposed to LIN-41 and *cdh-5* independently affecting AIB’s presynaptic output and AVA’s physiology in parallel.

### Future directions

Several open questions follow directly from this work. First, because *cdh-5* is a partial, not sole, LIN-41 effector in AIB, additional LIN-41 targets in this neuron remain to be identified. Second, although our transcriptomic and behavioral analyses focused specifically on AIB, LIN-41 and *let-7* are broadly regulated across the postmitotic nervous system (Fig. 2), raising the question of whether this same timer acts through distinct molecular effectors in other neurons, and whether these parallel, neuron-specific programs are coordinated with one another to produce nervous-system-wide behavioral maturation; resolving the technical barriers to confirmable cell-type-specific LIN-41 depletion (see above) will be necessary to address this directly. Third, this work, together with our previous characterization of the *lin-4*/*lin-14* axis,^20^ establishes that the *C. elegans* nervous system deploys at least two sequential, molecularly distinct heterochronic timers to coordinate its maturation. Whether additional modules - either yet-unidentified heterochronic genes acting within this same pathway or distinct timing mechanisms operating outside of it entirely, such as circadian or metabolic signaling - also contribute remains an open and experimentally tractable question. Finally, demonstrating that this timer acts independently of hormonal input does not imply that it is insensitive to environmental influence more broadly. Much as cell-autonomous circadian oscillators are nonetheless entrained by external light-dark cycles, *C. elegans* already couples environmental cues such as food availability, population density, and temperature to *let-7*-family transcription through DAF-12 and the dauer pathway (see above). Whether these or other environmental inputs similarly modulate the precise timing of the AIB-intrinsic mechanism described here remains an important open question, directly relevant to understanding how organisms flexibly adjust the timing of behavioral maturation to match environmental circumstances.^4^

### Broader significance

These findings extend the functional reach of the *let-7*/LIN-41 heterochronic axis from its canonical role in somatic tissue differentiation^12^ to the developmental tuning of a defined neural circuit and the behavior it produces. The conserved LIN-41/TRIM71 module times developmental transitions across a striking range of tissues and species. In mammals, TRIM71 is required for normal neural progenitor proliferation and differentiation during embryonic neurogenesis, and mono-allelic mutations in its RNA-binding NHL domain cause human congenital hydrocephalus by driving premature neural stem cell differentiation and depleting the progenitor pool, a strikingly direct parallel to the precocious maturation phenotypes we observe upon LIN-41 loss.^17,18^ TRIM71 similarly promotes the G1-S transition and proliferative capacity of mouse embryonic stem cells by repressing the cell-cycle inhibitor *Cdkn1a*,^50^ and most recently has been shown to time the maturation of the auditory sensory organ in mice, with disease-causing human mutations in *TRIM71* now linked to hearing loss in addition to congenital hydrocephalus.^51^ Together with the independent emergence of *LIN28B* from GWAS of pubertal timing^26^ and the requirement for Lin28/let-7 signaling in neural stem cell commitment timing,^16^ these findings suggest that the pathway described here may represent a deeply conserved, cell-intrinsic complement to the mechanisms that coordinate behavioral and neuronal maturation with organismal maturation more broadly.

Our findings reveal that the conserved let-7→lin-41 module acts as a cell-intrinsic timer that orchestrates the juvenile to adult transition in neurons. While extrinsic cues such as sensory inputs and hormonal signals have long been considered the primary drivers of postnatal circuit maturation, our work demonstrates that neurons possess internal developmental clocks that schedule key morphological and functional transitions. The conservation of this intrinsic timer in *C. elegans* suggests that analogous mechanisms may regulate the maturation of vertebrate neuronal circuits, including those implicated in neurodevelopmental and psychiatric disorders emerging across the postnatal developmental periods.

## MATERIALS AND METHODS

### Strains and Maintenance

*Caenorhabditis elegans* strains were maintained at 20°C on NGM plates seeded with OP50 *Escherichia coli*, unless otherwise indicated. All experiments were performed using hermaphrodites unless otherwise specified. All strains used in are detailed in Supplementary Table 1.

### Strain generation

#### AIB::INTACT

To generate the AIB::INTACT tag (*npp-9::mCherry::3xFLAG*), an *inx-1* promoter and the INTACT tag were cloned together using Gibson assembly. The construct was injected (5 ng µl^−1^ with 100 ng µl^−1^ digested OP50 DNA) and the resulting extrachromosomal array strain was integrated into the genome using standard ultraviolet irradiation methods. This was followed by six rounds of backcrossing to N2 to generate otIs746.

#### AIB-specific lin-41 overexpression

The *inx-1* promoter were PCR amplified from genomic DNA for specific expression in AIB neuron. *Lin-41* cDNA was obtained from Dharmacon. The promoter fragments and the *lin-41* cDNA were fused together by Gibson assembly. The constructs were injected at 50 ng µl^−1^ into pha-1 (e2123) with co-injection markers *npr-9p*::tagRFP (50 ng µl^−1^) and pha-1 (+) (50 ng µl^−1^). Extrachromosomal array lines were selected according to standard protocol.

#### AIB-specific cla-1 expression

The *inx-1* promoter was PCR amplified from genomic DNA for specific expression in AIB neuron and fused to *gfp::cla-1* by Gibson assembly. The construct was then injected with co-injection markers (*inx-1p::tagRFP*, *flp-18p::tagRFP*, *Cb-unc-119(+)*) into *unc-119(ed9)* animals. Extrachromosomal array lines were selected according to standard protocol and integrated into the genome using standard ultraviolet irradiation methods.

#### All other strains

*lin-41a (syb9408)* was generated by SUNY Biotech. *kyIs620* was gifted from the Bargmann lab. *xeSi182* and *xeSi202* were gifted from Grosshans Lab. *xr76* was gifted from Chang Lab. All other strains were previously published, and/or obtained from CGC and/or crosses with these strains as detailed in Supplementary Table 1.

### Synchronization and Staging

To obtain synchronized populations, well-fed gravid adults were treated with hypochlorite/NaOH, and the released embryos were allowed to hatch overnight in M9 buffer, arresting the larvae at the L1 stage. Synchronized L1 larvae were plated onto OP50-seeded NGM plates and grown at 20 °C without starvation until the desired developmental stage. Animals were collected 30 ± 2 h, 40 ± 2 h and 53 ± 2 h after plated on food for the L3, L4 and adult stages, respectively. These time points were chosen such that the animals were in the middle of each larval stage or relatively early in adulthood for the analysis. Vulva morphology were further used to confirm staging. L4 animals were further staged as previously described.^52^ L4.0-L4.2 animals were defined as early L4, L4.3-L4.6 animals as mid-L4, and L4.7-L4.9 as late-L4.

### Microscopy

Animals were immobilized in 4 µl of 1% sodium azide on 4% agarose pads. Images were acquired on a Nikon Eclipse Ti2 inverted microscope equipped with a Yokogawa CSU-W1 spinning disk confocal unit and a Kinetix camera (01-KINETIX-M-C). Laser power, exposure time, and gain were kept identical across all genotypes and developmental stages within each experiment.

### Image analysis

Images were analyzed using NIS-Elements AR, 6.20.02 (Nikon). For cytoplasmic LIN-41::GFP, we used the panneuronal RFP nuclear marker to generate a 3D spherical object for each neuron across the z-stack; we then defined a surrounding cytoplasmic region by extending outward from each nuclear sphere and quantified GFP intensity within this region. For the nuclear GFP-PEST::H2B transcriptional and post-transcriptional reporters, we similarly used the panneuronal RFP nuclear marker to generate a 3D spherical object for each neuron, and quantified GFP intensity directly within each nuclear sphere. For both reporters, per-neuron values were averaged across the nervous system to yield a single value per animal. For CLA-1::GFP, we identified individual presynaptic puncta in the AIB-AVA region, defined each as a 3D spherical object, and measured the mean GFP intensity within each punctum. For AVA GCaMP, we maximum-intensity projected z-slices containing the AVA cell body, manually drew a region of interest around the AVA soma, and measured the mean fluorescence intensity within this region. For all measurements, background fluorescence, measured from an adjacent region lacking neuronal signal, was subtracted from the corresponding raw value.

### Worm Locomotion Tracking

For tracking plates, 10 mL of NGM was poured into 60 mm plates. OP50 was grown overnight at 37 °C in LB broth, and 200 µL of culture was seeded onto each plate and spread into a thin, even lawn, which was dried overnight at room temperature before use.

Immediately before recording, 10-15 animals were transferred with a platinum wire pick onto an OP50-seeded tracking plate, and video acquisition was started without an acclimation period. Locomotion was recorded using a WormLab imaging system (MBF Bioscience, Williston, VT, USA) equipped with a Basler acA2440-35um camera (Basler AG, Ahrensburg, Germany) and a Nikon AF Micro-Nikkor 60 mm f/2.8D lens, under transmitted illumination at room temperature. Videos were acquired at 2456 × 2052 pixel resolution and 7.5 frames per second. Each plate was recorded for 5 min.

Recorded videos were batch-processed in WormLab (version 2024, MBF Bioscience) using the default settings for movement analysis. Head and tail assignments were inspected for every track and manually corrected where necessary. Tracks were excluded from analysis if the animal left the field of view at any frame, if the track was interrupted, or if the animal did not move during the recording.

### Auxin-Inducible Degradation

Targeted protein degradation was performed using the auxin-inducible degron 2 (AID2) system with the ligand 5-Ph-IAA.^53^ Auxin plates were prepared by autoclaving standard NGM and cooling it to 55 °C, after which a 1 mM stock of 5-Ph-IAA (HY-134653, MedChemExpress, Monmouth Junction, NJ, USA) in ethanol was added to a final concentration of 1µM. Plates (60 mm) were poured at 10 mL per plate, covered with foil to protect from light, and dried overnight at room temperature. Each plate was then seeded with 200 µL of OP50, dried overnight, wrapped in foil, and stored at 4 °C for up to one week. Control plates were prepared identically with an equal volume of ethanol in place of 5-Ph-IAA.

Synchronized L1 larvae were plated directly onto 5-Ph-IAA or ethanol control plates and maintained at 20 °C until they reached the developmental stage to be assayed, such that animals were continuously exposed to the ligand from hatching until the start of the assay (L4 or adult). Only the assayed generation was exposed; parental animals were maintained on standard NGM plates. Tracking plates did not contain 5-Ph-IAA or ethanol, so exposure ended when animals were transferred for recording.

### Histamine Chloride Tracking

Histamine chloride (HisCl) was used to acutely silence the AIB neuron.^31^ Histamine plates were prepared by autoclaving standard NGM and cooling it to 55 °C, after which a 1 M stock of histamine dihydrochloride was added to a final concentration of 10 mM. Plates (60 mm) were poured at 10 mL per plate, covered with foil to protect from light, and dried overnight at room temperature. Each plate was then seeded with 200 µL of OP50, dried overnight, wrapped in foil, and stored at 4 °C for up to one week. Control plates were prepared identically without histamine dihydrochloride.

Upon reaching the appropriate larval stage, 10–20 animals were transferred onto either control or histamine chloride plates and allowed to remain on the plate for 2–3 min prior to recording, to allow sufficient time for AIB silencing. Animals were then tracked for 5 min, kept under aluminum foil and in a room without ambient light throughout to prevent photodegradation of the histamine.

### INTACT for purification of affinity-tagged AIB neuronal nuclei

AIB (*inx-1p*)::INTACT control worms (otIs746) were grown on large plates (150 mm) with enriched peptone medium and coated with NA22 bacteria to allow for the growth of large quantities of worms: 100,000 worms can grow from synchronized L1 stage to gravid adults on a single plate. The animals were collected at the respective stage as described above. Around 600,000 animals were collected for each replicate. At the time of collection, animals were washed off the plate with M9, washed three times with M9, lightly fixed with cold RNase-free *N*,*N*-dimethylformamide (DMF, Sigma D4551) for 2 min before washing three times with 1× PBS. INTACT was performed as previously described.^20^ All of the following steps were performed in cold rooms (4 °C) to minimize the degradation of the RNA and protein tag. The animals were homogenized mechanically using disposable tissue grinders (Thermo Fisher Scientific) in 1× hypotonic buffer (1× HB: 10 mM Tris pH 7.5, 10 mM NaCl, 10 mM KCl, 2 mM EDTA, 0.5 mM EGTA, 0.5 mM spermidine, 0.2 mM spermine, 0.2 mM dithiothreitol, 0.1% Triton X-100 and 1× protease inhibitor). After each round of mechanical grinding (60 turns of the grinder), the grinder was washed with 1 ml 1× HB and the entire homogenate was centrifuged at 100*g* for 3 min. The supernatant was collected for later nuclei extraction and the pellet was put under mechanical grinding and centrifugation for four additional rounds. The supernatants collected from each round were pooled, dounced in a glass dounce and gently passed through an 18-gauge needle twenty times to further break down small clumps of cells. The supernatant was then centrifuged at 100*g* for 10 min to further remove debris and large clumps of cells. Nuclei were isolated from the supernatant using Optiprep (Sigma-Aldrich): after centrifugation, the supernatant was collected in a 50 ml tube, with added nuclei purification buffer (1× NPB: 10 mM Tris pH 7.5, 40 mM NaCl, 90 mM KCl, 2 mM EDTA, 0.5 mM EGTA, 0.5 mM spermidine, 0.2 mM spermine, 0.2 mM dithiothreitol, 0.1% Triton X-100 and 1× protease inhibitor) to 20 ml, and layered on top of 5 ml of 100% Optiprep and 10 ml of 40% Optiprep. The layered solution was centrifuged at 5,000*g* for 10 min in a swinging-bucket centrifuge at 4 °C. The nuclei fraction was collected at the 40/100% Optiprep interface. After removing the top and bottom layers, leaving a small volume containing the nuclei, the process was repeated two more times. After the final collection of the crude nuclei fraction, the volume was added to 4 ml with 1× NPB and precleared with 10 µl of Protein G Dynabeads and 10 µl of M270 carboxylated beads for 30 min to 1 h (Invitrogen). The precleared nucleus extract was then removed, and 50 µl was taken out as input samples (total nuclei). The rest was incubated with 30 µl of Protein G Dynabeads and 3 µl of anti-Flag M2 antibodies (Sigma-Aldrich) overnight to immunoprecipitate (IP) the neuronal nuclei. The next day, the immunoprecipitated neuronal nuclei/beads were washed 6-8 times with 1× NPB for 10-15 min each time. The resulting immunoprecipitated neuronal nuclei/beads were resuspended in 50 µl 1× NPB, and a small aliquot was used to check with DAPI staining to quality-check the procedure for the following: (1) sufficient quantities of nuclei were immunoprecipitated; (2) nuclei were intact and not broken; and (3) the majority of bound nuclei were single, mCherry-labelled neuronal nuclei, and minimal nuclei clumps and large tissue chunks were immunoprecipitated. Samples that did not satisfy these quality checks were not used for downstream processing. The resulting input and neuronal IP samples were used for isolation of total RNA using the Nucleospin RNA XS kit according to the manufacturer’s protocol (Takara). RNA-seq libraries were prepared using the Universal RNA-seq kit (Tecan) according to the manufacturer’s protocol. The libraries were sequenced on Illumina NextSeq 500 machines with 75 bp single-end reads.

### Sample selection and RNA-seq alignment

Bulk RNA-seq libraries were generated from INTACT-purified AIB neurons (IP) and matched whole-animal input (Input) samples across three *C. elegans* developmental stages: L3, L4, and Adult. Reads were aligned using the nf-core/rnaseq pipeline v3.26.0 with the Singularity execution profile against the WBcel235 reference genome. Sample identity, IP/Input status, developmental stage, and replicate number were maintained throughout processing. The final analysis set comprised of the following samples: L3 (n = 3 replicates), L4 (n = 4 replicates), and Adult (n = 5 replicates), each with paired IP and Input libraries.

### Quality control

Prior to differential expression modeling, we assessed sample quality using a blind variance-stabilizing transformation (VST) that does not incorporate the experimental design, avoiding bias in the QC assessment toward the comparison of interest. This included per-sample library size and gene detection counts, principal component analysis (PCA) across all samples, hierarchical clustering of sample-to-sample distances, and a sample distance heatmap annotated by developmental stage and IP/Input status. No samples were flagged as clear technical outliers on the basis of these metrics.

### Differential expression modeling

We performed differential expression analysis using DESeq2 with a design formula of ∼IP_Input + stage, which estimates the effect of IP/Input status while controlling for developmental stage, and vice versa. L3 was set as the reference (baseline) stage, since it was the earliest stage retained in this analysis. Genes with fewer than 10 total counts summed across all samples were excluded prior to model fitting as a standard low-count noise filter. Dispersion estimates were reviewed following model fitting to confirm an appropriate fit to the mean-variance relationship before proceeding to downstream contrasts.

### Differential expression between IP and Input

We extracted the IP versus Input effect directly from the fitted model (the IP_Input coefficient, controlling for stage) to identify individual genes significantly enriched or depleted in the IP fraction. Significantly enriched genes (adjusted p < 0.05, log2 fold change > 1) that overlapped with the curated AIB marker gene set were highlighted to visually demonstrate that the transcripts most strongly enriched by IP correspond to known AIB-specific genes, consistent with successful cell-type-specific purification.

### AIB-specific transcript enrichment in IP vs. Input

To confirm that the INTACT purification successfully enriched for AIB neuron-specific transcripts, we calculated, for each sample, the proportion of DESeq2-normalized counts attributed to a curated AIB marker gene set, derived from AIB cluster-specific single-cell expression data.^33^ This proportion was compared between IP and Input samples using a Wilcoxon rank-sum test, both with all developmental stages pooled and separately within each stage, to confirm the enrichment held consistently across development rather than being driven by a single stage. For visualization, each sample’s proportion was expressed as a log2 fold change relative to the mean proportion across all Input samples.

### AIB gene expression across development

To focus on AIB-specific changes across development and minimize ambient RNA effects, we took the top 500 AIB IP vs Input enriched genes (adjusted p < 0.05, log2 fold change > 1, baseMean>50) and conducted pairwise developmental DESeq2 comparisons.

### Figure generation and Statistical Analysis

Most graphs were plotted using Prism (GraphPad Prism, Boston, MA), and all figures were made in Adobe Illustrator (Adobe, San Jose, CA). Radar (“spider”) plots were generated using TesseraR, an in-house R/Shiny application for multi-parameter visualization (D.P. and H.S., unpublished). Statistical analyses for RNA-seq data are described above (DESeq2 Wald tests, Wilcoxon rank-sum tests, one-way ANOVA and Pearson correlation for PCA confounds, as specified for each analysis). For all other data, statistical analyses were conducted using Prism (GraphPad Prism, Boston, MA).

## ACKNOWLEDGEMENTS

We thank Luisa Cochella, Caroline Dias, Eduardo Leyva-Diaz, Sasanka Ramanadham, Bradley Yoder, and Sun Lab members (Shelby Lauzon and Serhat Turkmen) for thoughtful discussion and feedback on the manuscript. We also thank the Hobert, Grosshans, Chang, and Bargmann labs for donating strains for this studies. Other strains were provided by the CGC, which is funded by NIH Office of Research Infrastructure Programs (P40 OD010440). We also thank WormBase for providing essential genomic and genetic data curation.

## AUTHOR CONTRIBUTIONS

Conceptualization: CP, HL, and HS. Data Curation: CP, HL, DP, SG, and HS. Formal analysis: CP, HL, DP, SG, and HS. Funding acquisition: HS. Investigation: CP, HL, DP, SG, and HS. Methodology: CP, HL, DP, and HS. Project administration: CP, HL, and HS. Software: DP and HS. Supervision: HS. Validation: CP, HL, DP, and HS. Visualization: CP, HL, DP, and HS. Writing-original draft: HS. Writing-review & editing: CP, HL, DP, and HS.

## DATA AND CODE AVAILABILITY

RNA sequencing data generated in this study have been deposited in the Gene Expression Omnibus (GEO GSE358597) and will be available upon publication. Processed differential expression results underlying Fig. 5 are also provided in Supplementary Table 2. Analysis code used for RNA-seq differential expression modeling, quality control, and the pairwise developmental comparisons described in Methods will be available at GitHub upon publication. All *C. elegans* strains generated in this study are listed in Supplementary Table 1 and are available from the corresponding author upon request, or through the Caenorhabditis Genetics Center (CGC) where indicated. Further information and request for resources and reagents should be directed to and will be fulfilled by the lead contact, HaoSheng Sun.

## AI USAGE

During the preparation of this work, the author(s) used Claude (Anthropic) for language editing, proofreading, and checking internal consistency of terminology, citations, and formatting. The author(s) reviewed and edited the output as needed and take full responsibility for the content of the published article.

