## Supplementary Figures for "Genetic Timers let-7 and LIN-41/TRIM71 Control Neuronal Maturation Across the Juvenile to Adult Transition"

*These authors contributed equally*

†Correspondence: sunh@uab.edu (H.S.)


#### Contents


Supplementary Figure 1
Supplementary Figure 2
Supplementary Figure 3
Supplementary Figure 4
Supplementary Figure 5
Supplementary Figure 6
Supplementary Figure 7
Supplementary Figure 8
Supplementary Figure 9
Supplementary Table 1
Supplementary Table 2

### Supplementary Figures

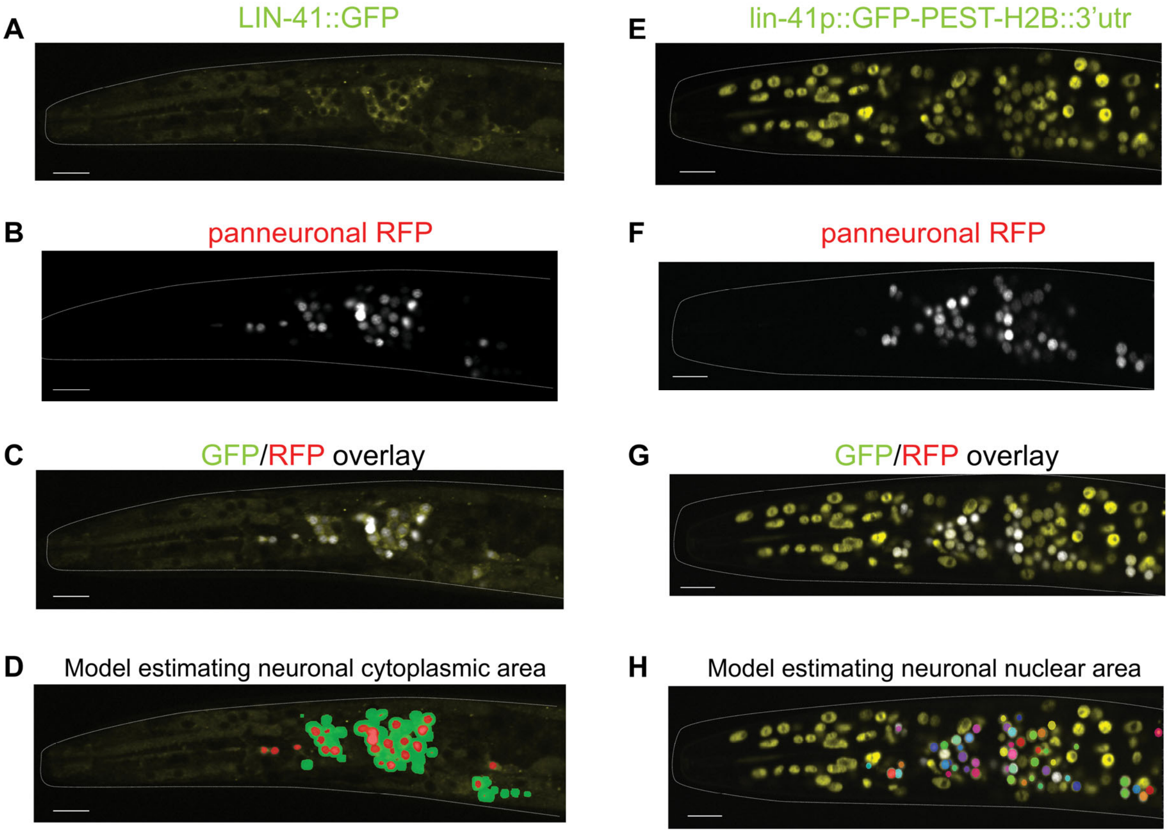


**Supplementary Figure 1. Image analysis pipeline for quantifying cytoplasmic and nuclear LIN-41 reporter expression in the postmitotic nervous system, as in Figure 2.** **(A)** Representative image of endogenous LIN-41::GFP expression, showing its cytoplasmic localization. **(B)** Representative image of pan-neuronal RFP expression (nuclear), used to identify neurons, in the same animal. **(C)** Overlay of GFP and RFP signal from (A) and (B). **(D)** Representative output of the image analysis model used to estimate neuronal cytoplasmic area for quantification of LIN-41::GFP signal, using RFP-marked nuclei (red) to assign cytoplasmic regions (green) to individual neurons. **(E)** Representative image of *lin-41p::GFP-PEST-H2B::3’UTR* reporter expression, showing its nuclear localization. **(F)** Representative image of pan-neuronal RFP expression (nuclear) in the same animals. **(G)** Overlay of GFP and RFP signal from (E) and (F). **(H)** Representative output of the image analysis model used to estimate neuronal nuclear area for quantification of GFP-PEST-H2B reporter signal, with individual identified neuronal nuclei pseudocolored. Scale bars, 10 µm.

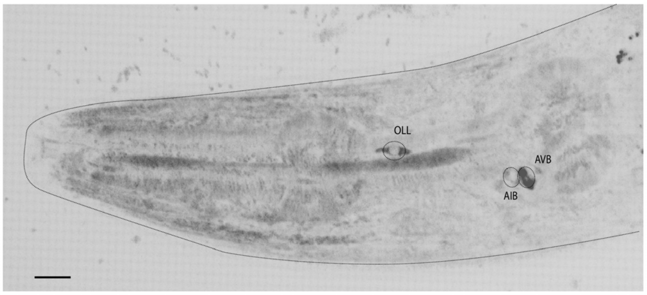


**Supplementary Figure 2. Residual LIN-41 expression persists in a small subset of neurons into late L4 and adulthood.** Representative image of the head region of an adult animal expressing the endogenous LIN-41(mNeonGreen) reporter (as in Fig. 2B), showing residual fluorescence in a subset of identified neurons, OLL, AVB, and AIB, at a stage when GFP is undetectable in the majority of neurons. Image was overexposed to show weaker adult neuron expressions. OLL and AVB showed stronger residual expression that was consistently observed across animals, while AIB showed comparatively weak expression that was not consistently detected. Worm body and neuron outlines are indicated by dotted lines. Scale bar, 10 µm.

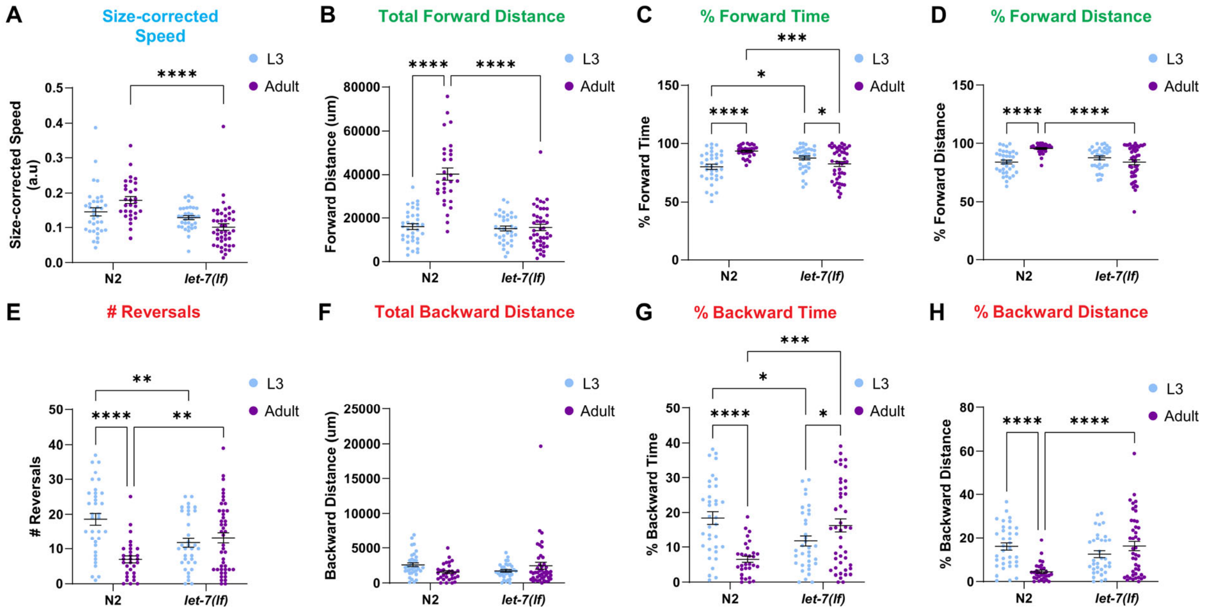


**Supplementary Figure 3. *let-7(lf)* mutants show behavioral juvenization across multiple locomotor parameters.** Behavioral parameters in control (N2) vs. *let-7(lf)* animals at the L3 and adult stages, corresponding to the full parameter set summarized in the Fig. 3B behavioral fingerprint. **(A)** Size-corrected speed. **(B)** Total forward distance. **(C)** Percent time spent in forward locomotion. **(D)** Percent distance traveled forward. **(E)** Number of reversals. **(F)** Total backward distance. **(G)** Percent time spent in backward locomotion. **(H)** Percent distance traveled backward. Each dot represents one animal; n = 30-44 per group, pooled from 2 independent experiments. Black bars indicate mean ± SEM. Statistical comparisons by two-way ANOVA with Holm-Šídák's multiple comparisons test; *$p < 0.05$, **$p < 0.01$, ***$p < 0.001$, ****$p < 0.0001$.

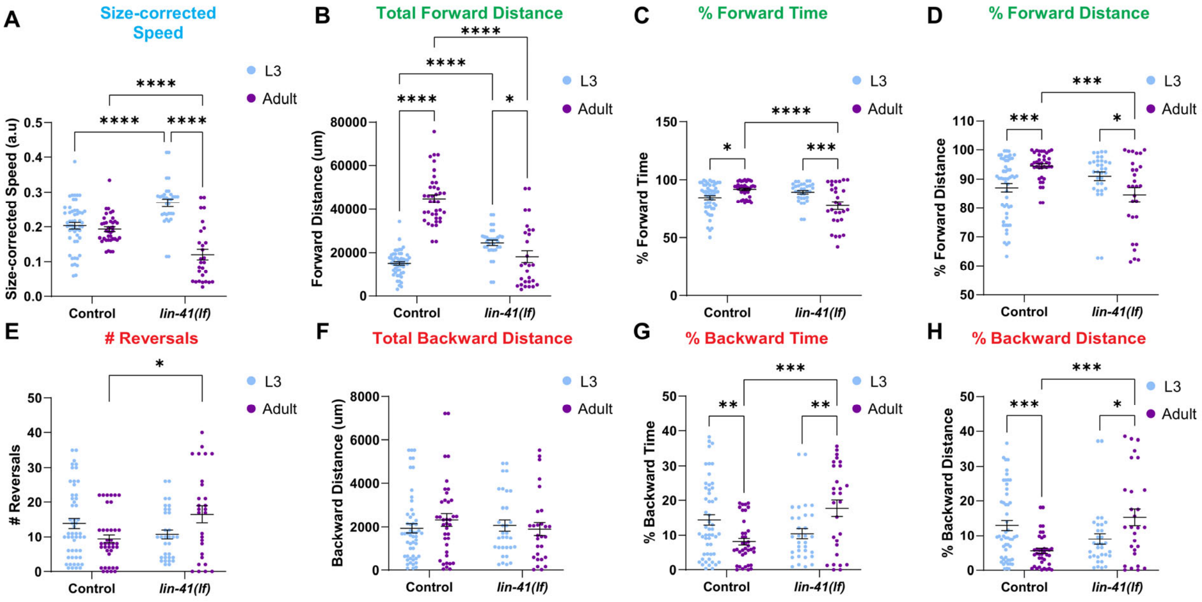



**Supplementary Figure 4. *lin-41(lf)* mutants show broad, precocious changes in locomotor behavior at the L3 stage, followed by a reversal of the normal developmental trend across the juvenile-to-adult transition.** Behavioral parameters in control (N2) vs. *lin-41(lf)* animals at the L3 and adult stages, corresponding to the full parameter set summarized in the Fig. 3C behavioral fingerprint. **(A)** Size-corrected speed. **(B)** Total forward distance. **(C)** Percent time spent in forward locomotion. **(D)** Percent distance traveled forward. **(E)** Number of reversals. **(F)** Total backward distance. **(G)** Percent time spent in backward locomotion. **(H)** Percent distance traveled backward. Each dot represents one animal; n = 28-52 per group, pooled from 4 independent experiments. Black bars indicate mean ± SEM. Statistical comparisons by two-way ANOVA with Holm-Šídák's multiple comparisons test; *$p < 0.05$, **$p < 0.01$, ***$p < 0.001$, ****$p < 0.0001$.

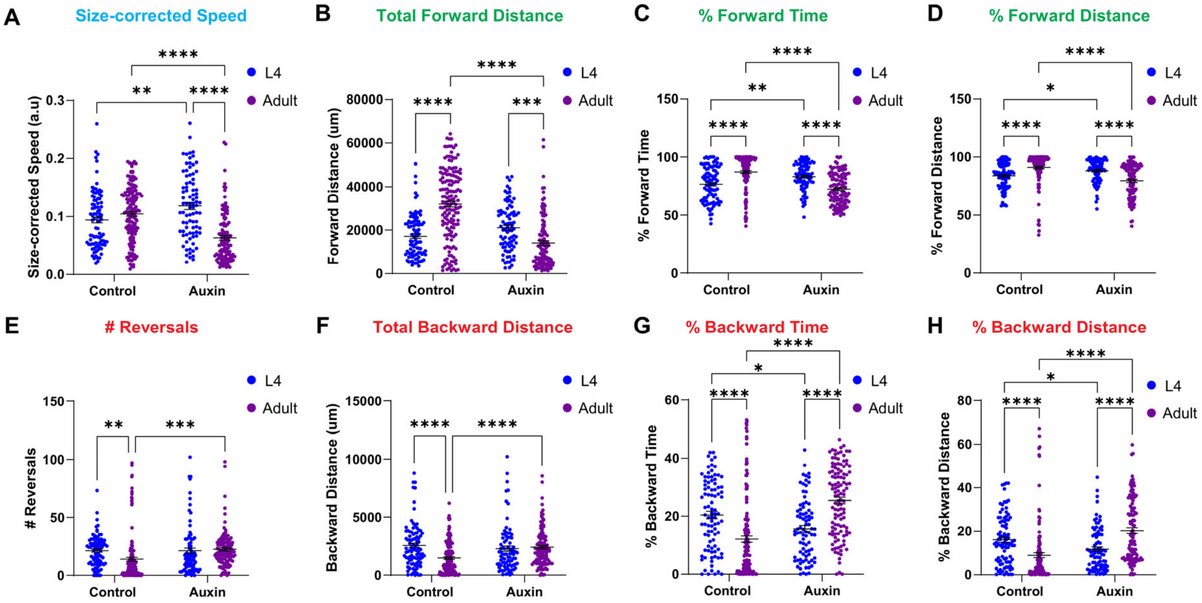


**Supplementary Figure 5. Post-embryonic LIN-41 depletion recapitulates the broad behavioral changes of *lin-41(lf)* mutants, including a reversal of the normal developmental trend across the juvenile-to-adult transition.** Behavioral parameters for control vs. auxin-treated LIN-41::AID animals at the L4 and adult stages, corresponding to the full parameter set summarized in the Fig. 3D behavioral fingerprint. **(A)** Size-corrected speed. **(B)** Total forward distance. **(C)** Percent time spent in forward locomotion. **(D)** Percent distance traveled forward. **(E)** Number of reversals. **(F)** Total backward distance. **(G)** Percent time spent in backward locomotion. **(H)** Percent distance traveled backward. Each dot represents one animal; n = 84-156 per group, pooled from 4 independent experiment. Black bars indicate mean ± SEM. Statistical comparisons by two-way ANOVA with Holm-Šídák's multiple comparisons test; *$p < 0.05$, **$p < 0.01$, ***$p < 0.001$, ****$p < 0.0001$.

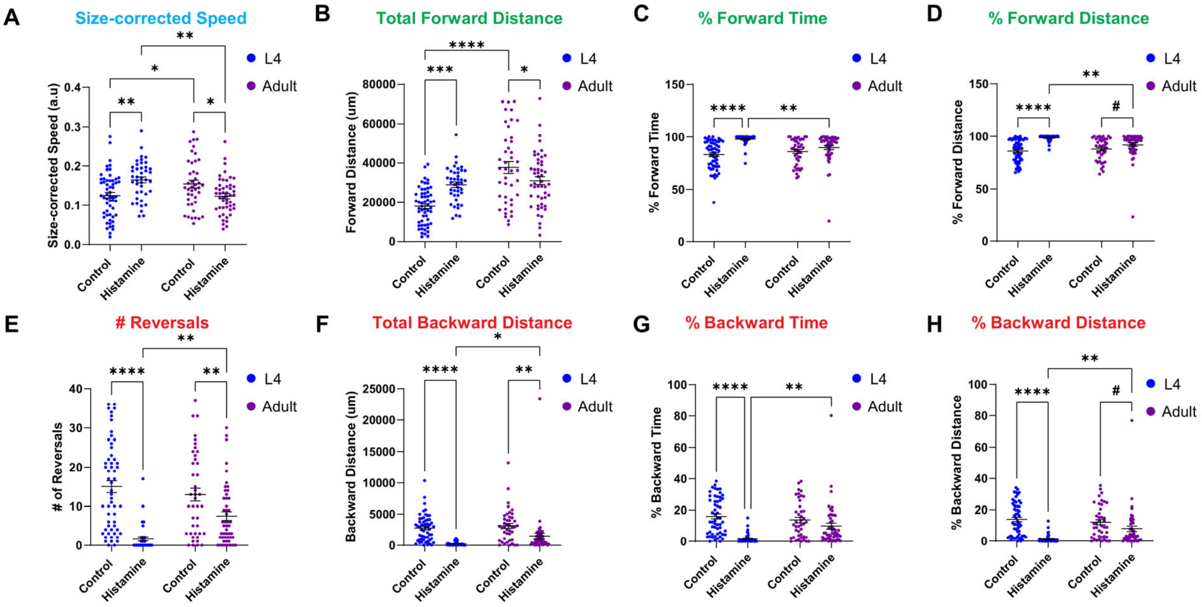


**Supplementary Figure 6. AIB silencing produces an attenuation of its effects on forward and backward locomotion and opposite regulation in speed in L4 vs adult animals.** Behavioral parameters in control vs. histamine-treated animals expressing HisCl1 in AIB, at the L4 and adult stages, corresponding to the full parameter set summarized in the Fig. 4C behavioral fingerprint. **(A)** Size-corrected speed. **(B)** Total forward distance. **(C)** Percent time spent in forward locomotion. **(D)** Percent distance traveled forward. **(E)** Number of reversals. **(F)** Total backward distance. **(G)** Percent time spent in backward locomotion. **(H)** Percent distance traveled backward. Each dot represents one animal; n=41-56 per group, pooled from 2 independent experiments. Black bars indicate mean ± SEM. Statistical comparisons by two-way ANOVA with Holm-Šídák's multiple comparisons test; #$0.05<P<0.1$, *$p < 0.05$, **$p < 0.01$, ***$p < 0.001$, ****$p < 0.0001$.

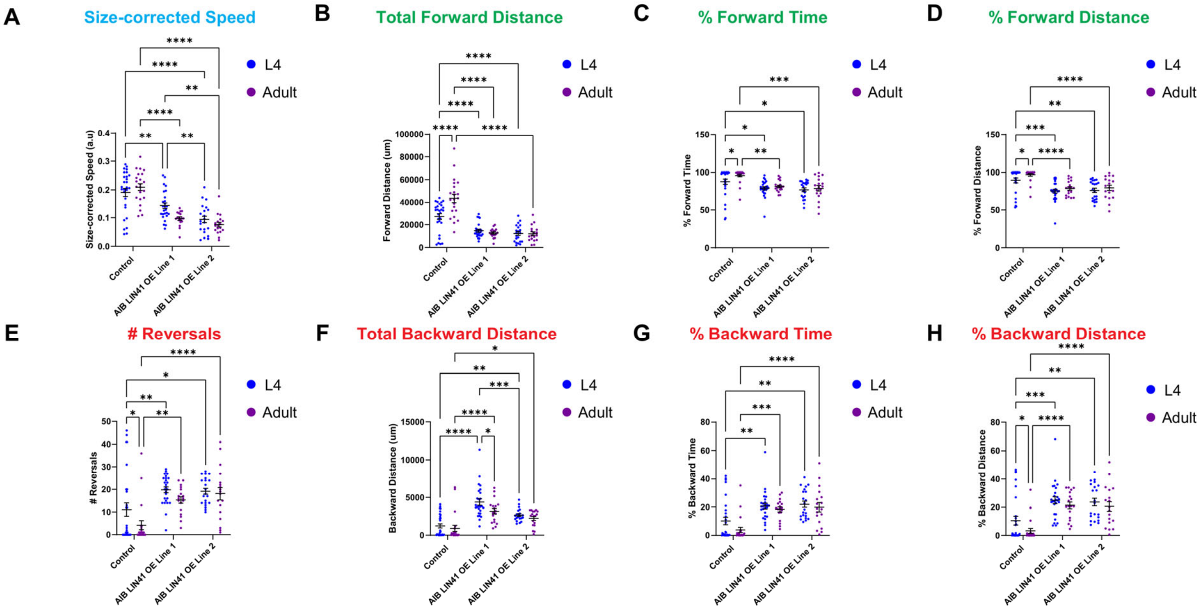


**Supplementary Figure 7. AIB-specific LIN-41 overexpression produces a sustained juvenile behavioral signature.** Behavioral parameters in control vs. two independent AIB LIN-41-overexpressing lines, at the L4 and adult stages, corresponding to the full parameter set summarized in the Fig. 4G behavioral fingerprint. **(A)** Size-corrected speed. **(B)** Total forward distance. **(C)** Percent time spent in forward locomotion. **(D)** Percent distance traveled forward. **(E)** Number of reversals. **(F)** Total backward distance. **(G)** Percent time spent in backward locomotion. **(H)** Percent distance traveled backward. Each dot represents one animal; n= 18-28 per group. Black bars indicate mean ± SEM. Statistical comparisons by two-way ANOVA with Holm-Šídák's multiple comparisons test; *$p < 0.05$, **$p < 0.01$, ***$p < 0.001$, ****$p < 0.0001$.

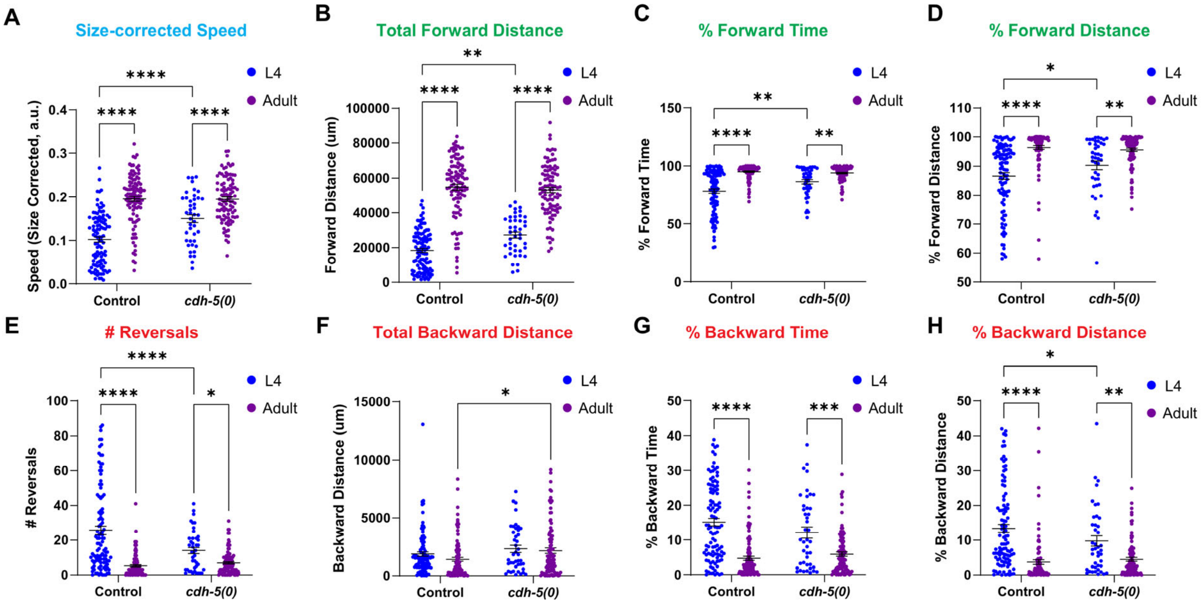



**Supplementary Figure 8. *cdh-5(0)* mutants show broad, precocious maturation of locomotor behavior.** Behavioral parameters in control vs. *cdh-5(0)* animals, at the L4 and adult stages, corresponding to the full parameter set summarized in the Fig. 6D behavioral fingerprint. **(A)** Size-corrected speed. **(B)** Total forward distance. **(C)** Percent time spent in forward locomotion. **(D)** Percent distance traveled forward. **(E)** Number of reversals. **(F)** Total backward distance. **(G)** Percent time spent in backward locomotion. **(H)** Percent distance traveled backward. Each dot represents one animal, N=42-105 per group, pooled from 3 independent experiments/cohorts. Black bars indicate mean ± SEM. Statistical comparisons by two-way ANOVA with Holm-Šídák's multiple comparisons test; *$p < 0.05$, **$p < 0.01$, ***$p < 0.001$, ****$p < 0.0001$.

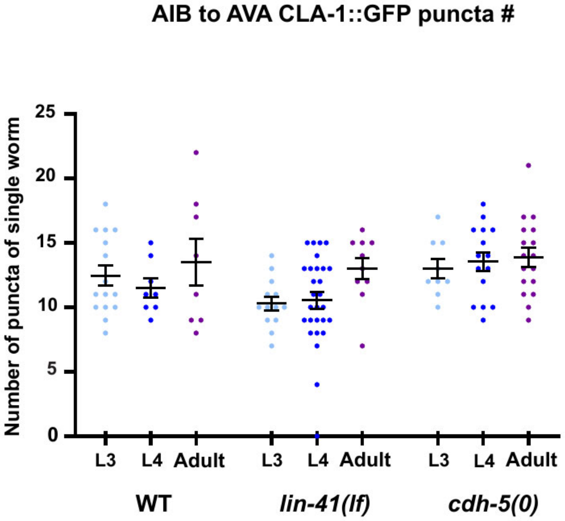


**Supplementary Figure 9. CLA-1::GFP puncta number at AIB-AVA synapses is unchanged across development and genotypes.** (A) Number of AIB CLA-1::GFP puncta in the AIB-AVA synaptic region per animal in wild-type, *lin-41(ma104)*, and *cdh-5(ot1093)* animal at the L3, L4, and adult stages. Puncta were detected as 3D spheres in NIS-Elements and counted per animal. Each dot represents one animals. n= 8-28 per group. Data are presented as mean ± SEM.

### Supplementary Tables

#### Supplementary Table 1. *C. elegans* strains used in this study.

Strain source, name, full genotype, and the figure(s) in which each strain was used. "This paper" indicates strains generated for this study; other strains were obtained from the *Caenorhabditis* Genetics Center (CGC) or as gifts from other laboratories, as indicated. Transgene and allele names follow standard *C. elegans* nomenclature.

*Provided as a separate file: Supplementary_Table_1_Strain_List.xlsx*

#### Supplementary Table 2. Differential expression results for AIB INTACT-IP RNA-seq.

This table reports DESeq2 differential expression results underlying Figure 5, organized into five tabs:

**(1) IP vs. Input, all genes.** Genome-wide differential expression results for the IP vs. Input comparison (the *IP_Input* coefficient, controlling for developmental stage; see Methods), reported for all genes passing the low-count filter (≥10 total counts summed across all samples). Columns: gene ID, gene name, baseMean, log2FoldChange, lfcSE, stat, pvalue, padj.

**(2) Top 500 IP-enriched genes.** The 500 genes most significantly enriched in IP relative to Input (ranked by adjusted p-value among genes with log2FoldChange > 1 and baseMean > 50; see Methods), used as the filtered AIB-enriched gene set for the developmental comparisons in (3)-(5) and Fig. 5D-F. Columns as in (1).

**(3) L4 vs. L3 (top 500 genes).** DESeq2 results for the L4-vs-L3 pairwise comparison within IP samples, restricted to the 500 genes identified in (2). Columns: gene ID, gene name, baseMean, log2FoldChange, lfcSE, stat, pvalue, padj.

**(4) Adult vs. L4 (top 500 genes).** DESeq2 results for the Adult-vs-L4 pairwise comparison within IP samples, restricted to the 500 genes identified in (2). Columns as in (3).

**(5) Adult vs. L3 (top 500 genes).** DESeq2 results for the Adult-vs-L3 pairwise comparison within IP samples, restricted to the 500 genes identified in (2). Columns as in (3).

A sixth tab, **Notes**, documents the meaning of each column and the direction convention used for the pairwise comparisons in tabs (3)-(5).

*Provided as a separate file: Supplementary_Table_2.xlsx*
